# Spatial encoding in area MT shapes motion perception

**DOI:** 10.64898/2026.12.04.771346

**Authors:** Lucia Arancibia, Jacob L. Yates, Alexander C. Huk, Alexandre Hyafil, Klaus Wimmer

## Abstract

Judging the moving direction of a visual stimulus often requires integrating noisy, dynamic information across both time and space. In primates, neurons in the middle temporal area (MT) encode instantaneous motion evidence within their receptive fields, and downstream areas integrate these signals over time. Standard models of this process assume that, at a certain point in time, the sensory representation of evidence is a uniform, linear sum of the motion flow across the visual field. Here, we show that the momentary representation of motion evidence is modulated by the spatial configuration of the stimulus through nonuniform inputs and divisive interactions between MT neurons, in a way that impacts perceptual choices. In a motion discrimination task, we find that macaque choices integrate motion signals sublinearly with (i) weaker impact of motion further away from the fovea, (ii) sublinear summation of concurrent motion signals and (iii) spatial suppression effects attenuating the responses to motion in the center of the stimulus. To investigate the neural basis of these effects, we used nonlinear regression models and found nonuniform, heterogeneous spatial substructure within their receptive fields. All three behavioral signatures of nonlinear spatial integration were recapitulated in a physiology-constrained network model of MT, arguing for a sensory origin of these effects. Moreover, we tied mechanistically each of these signatures to a specific network property, namely: (i) cortical magnification, (ii) divisive normalization with (iii) local interactions. Taken together, our results bridge single neuron and network properties to behavior, highlighting the impact of nonlinear spatial integration in sensory circuits on the perception of spatially distributed motion signals.

## INTRODUCTION

Perceptual decisions require integrating uncertain sensory information distributed over time and space in order to carry out appropriate actions (Bogacz et al., 2006; Gold and Shadlen, 2007; Palmer et al., 2000). Understanding how different components of the rich sensory input are weighted and combined across the stages of decision making into a perceptual report is a central question in systems neuroscience. Visual motion discrimination has served as a model system for studying this transformation, and the neural pathway has been mapped out, with the middle temporal area (MT; Allman and Kaas 1971; Newsome and Pare 1988; Born and Bradley 2005; Yates et al. 2017) playing a key role. Firing rates of MT neurons represent instantaneous motion signals and their activity is related to the animal’s choices (Newsome and Pare, 1988; Britten et al., 1992, 1996; Katz et al., 2016). In these tasks, the evidence for a decision is distributed across both time and space, so forming a choice requires combining motion signals over the duration of the stimulus and over the visual field.

Classic studies of decision making have considered evidence integration mostly as a temporal process (Shadlen and Newsome, 1996; Huk and Shadlen, 2005). The weighting and accumulation of evidence over time has been measured in behavior, traced to neural activity in area MT and downstream areas (notably the lateral intraparietal cortex, or LIP), and captured in circuit models (Huk and Shadlen 2005; Kiani et al. 2008; Wang 2002; Wimmer et al. 2015; Yates et al. 2017; Levi et al. 2018; Prat-Ortega et al. 2021; Levi et al. 2023; Fig. 1c). While these models and analyses typically assume uniform linear weighting of sensory evidence across the visual field, parallel psychophysical studies have demonstrated that both geometry and location of the stimulus have nonlinear effects on perception (Van Doorn and Koenderink, 1984; Fredericksen et al., 1994; Tadin et al., 2003; Neri and Levi, 2009; Tadin et al., 2011; Nishida, 2011; Mukherjee et al., 2017), but the computations behind these spatial limits remain largely unknown (Fig. 1b).

**Figure 1.**
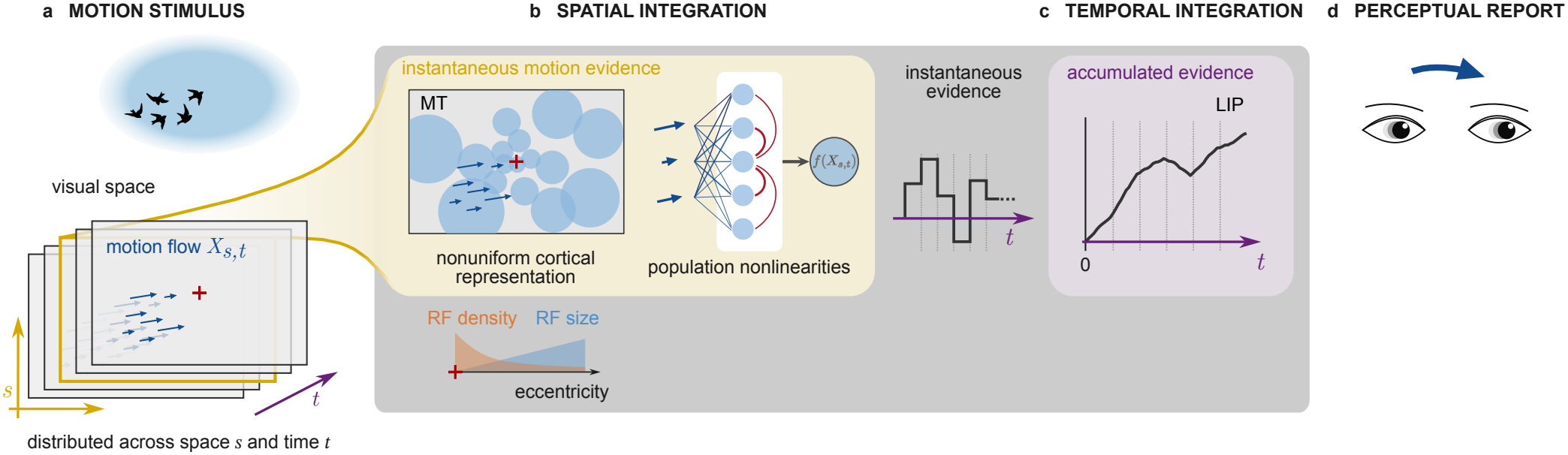
Spatial and temporal integration of evidence across scales in decision making. Schematic of the spatial and temporal integration framework. **(a)** The motion flow of a stimulus, such as the velocities of a flock of birds, distributed across visual space *s* (in retinotopic coordinates) and time *t*, is described by *X_s_*_,*t*_. **(b)** At each timepoint, MT neurons tuned to the direction of motion respond to local signals across space, with receptive fields covering space nonuniformly. Their combined response, shaped by nonlinear and possibly suppressive interactions between neurons generates a latent signal of the instantaneous motion evidence *f* (*X_s_*_,*t*_), a one-dimensional temporal signal. Nonlinear mechanisms underlying spatial integration (such as suppression “-” or facilitation “+” between simultaneously active locations) should be accounted for in a complete model of decisions (right box). **(c)** The temporal integration of this instantaneous evidence signal leading to decision buildup is reflected on the activity of LIP neurons, among other decision-related areas. **(d)** The accumulated evidence drives a perceptual report. Here, perceiving the overall velocity of a flying flock is reflected in a saccade in the same direction to keep the birds in sight.

Electrophysiological studies, on the other hand, have demonstrated that the activity of single MT neurons does not integrate linearly and uniformly motion signals inside their receptive fields. Their responses are shaped by antagonistic surrounds (Allman et al., 1985a; Tanaka et al., 1986; Born and Tootell, 1992; Xiao et al., 1997; Raiguel et al., 1995; Born and Bradley, 2005; Pack et al., 2005; Tsui and Pack, 2011), complex receptive field (RF) substructure (Womelsdorf et al., 2006; Cui et al., 2013; Richert et al., 2013), and nonlinear interactions between stimuli (Simoncelli and Heeger, 1998; Britten and Heuer, 1999; Rust et al., 2006; Huang et al., 2007). At the population level, representations also depend on location in the visual field, with the fovea represented by more neurons than the periphery, a phenomenon named “cortical magnification” (Gattass and Gross, 1981; Albright and Desimone, 1987; Maunsell and Essen, 1987; Raiguel et al., 1995). Although these properties point to MT as a candidate for the effects measured in motion perception (Tadin et al., 2003; Liu et al., 2016), a causal link between suppressive spatial effects in MT and the nonlinear spatial integration in perceptual decisions has never been established.

We therefore sought to investigate whether the spatial modulation of behavioral responses arises at the level of stimulus representation in sensory neurons. We leveraged on a dataset where perceptual responses and activity from single neurons in MT and LIP were jointly recorded while macaques assessed the overall direction of a complex motion stimulus. Crucially, the motion evidence in the stimulus was independently controlled across space and time (Yates et al., 2017; Levi et al., 2023). We could thus estimate the spatiotemporal mapping from the same stimulus to the animals’ choices, and to the spiking of MT neurons. Our analysis delineate the spatiotemporal integration of motion signals along the sensorimotor pathway and link them to the behavioral observations.

We found that animal choices are shaped by sublinear spatiotemporal integration of motion in sensory areas, where the impact of localized motion signals depended on their eccentricity as well as on their spatial configuration within the stimulus. Individual MT neurons displayed heterogeneous spatial integration patterns, modulated by eccentricity. We linked individual neuron response and choices by simulating the collective response of a population of motion-encoding neurons to the same motion stimuli used in the experiments. We found that cortical magnification and local normalization of activity were key to capture the effects observed in perceptual decisions. We propose that a full characterization of perceptual decision making should explain the mechanisms by which sensory inputs lead to neuronal responses, and how these responses are processed over time and space to generate perception.

## RESULTS

We propose in Figure 1a theoretical framework for spatiotemporal integration of motion signals that highlights how the properties of sensory circuits may affect behavior. A motion stimulus (e.g. a flock of bird) can be described by the temporal dynamics of the motion flow across the visual space (Fig. 1a). Because the low-level representation of this motion flow at each location and moment is usually noisy and ambiguous, the brain benefits from integrating this signal over both space and time to reach informed decisions (Bogacz et al., 2006; Gold and Shadlen, 2007; Brunton et al., 2013). Instantaneous motion signals in a visual scene, (e.g. each bird’s velocity) are represented in the responses of neuron in visual areas, primarily area MT (Figure 1b; Allman and Kaas 1971; Newsome and Pare 1988; Yates et al. 2017). The representation of motion across space in the population response can be distorted by several factors. First, the location and size of these receptive fields are not uniformly distributed. Rather, receptive fields are denser in the para-foveal region, while receptive fields increase in size at peripheral locations (Allman and Kass, 1975; Gattass and Gross, 1981; Albright et al., 1984; Raiguel et al., 1995). Second, neurons do not process motion signals homogeneously within their receptive fields (Womelsdorf et al., 2006; Majaj et al., 2007; Cui et al., 2013; Richert et al., 2013). Third, neurons also do not process motion signals independently but interact in a complex and nonlinear fashion, mostly between neurons with similar or neighbouring receptive fields (Simoncelli and Heeger, 1998; Britten and Heuer, 1999; Berezovskii and Born, 2000). All these effects are likely to shape the impact of each motion signal (e.g. each moving bird) on the instantaneous motion evidence carried by the population response. Temporal integration in the form of evidence accumulation is performed in downstream areas, notably the LIP (Yates et al. 2017; Hyafil et al. 2022; Fig. 1c). The evidence accumulated over both space and time represented in these areas form the basis for subsequent behavior, e.g. eye movements in the overall direction of motion. A crucial component of this framework is thus the separability of spatial and temporal integration between sensory areas (including MT) and decision-related areas (including LIP).

### Global motion discrimination in a spatiotemporally controlled task

A comprehensive understanding of spatial integration that links the scales of individual neurons, neural populations and behavior, requires a dataset where behavioral and neural activity are recorded during the same task, in response to stimuli with complex yet experimentally controlled spatiotemporal structure. Here, we analyzed data from macaque monkeys (n = 3, 203 sessions, 139464 trials overall) performing a motion-direction discrimination task, including simultaneously recorded activity from motion-selective MT units, and decision-related LIP units (Katz et al., 2016; Yates et al., 2017; Levi et al., 2018).

Monkeys reported the net motion evidence in a stimulus where motion information was controlled independently across time and spatial locations. Motion was presented in a display of Gabor patches at fixed, non-overlapping spatial locations, with evidence delivered in 7 consecutive temporal pulses lasting 150 ms each (Fig. 2a, b). On each pulse, a randomly selected subset of Gabors drifted coherently in one of two possible directions. Net pulse strength was defined as the number of coherently drifting Gabors in each pulse, signed by their drifting direction (sum across space *P_p_*, Fig. 2b). Monkeys report their choices with an eye-movement to one of two peripheral targets and were rewarded when their choice matched the net motion direction (sum across time and space). Across different sessions, the stimulus location was changed to different perifoveal locations (Fig. 2c), and the stimulus width was scaled by eccentricity to match the receptive fields (RFs) of MT neurons at that eccentricity. Additionally, a subset of sessions include the recorded responses of neurons in LIP which carry decision-related signals. This combination of neural and perceptual responses to a controlled motion stimulus allowed tracking the sensorimotor transformation from spatially distributed motion evidence to the representation of the decision-making process, and finally behavior.

**Figure 2.**
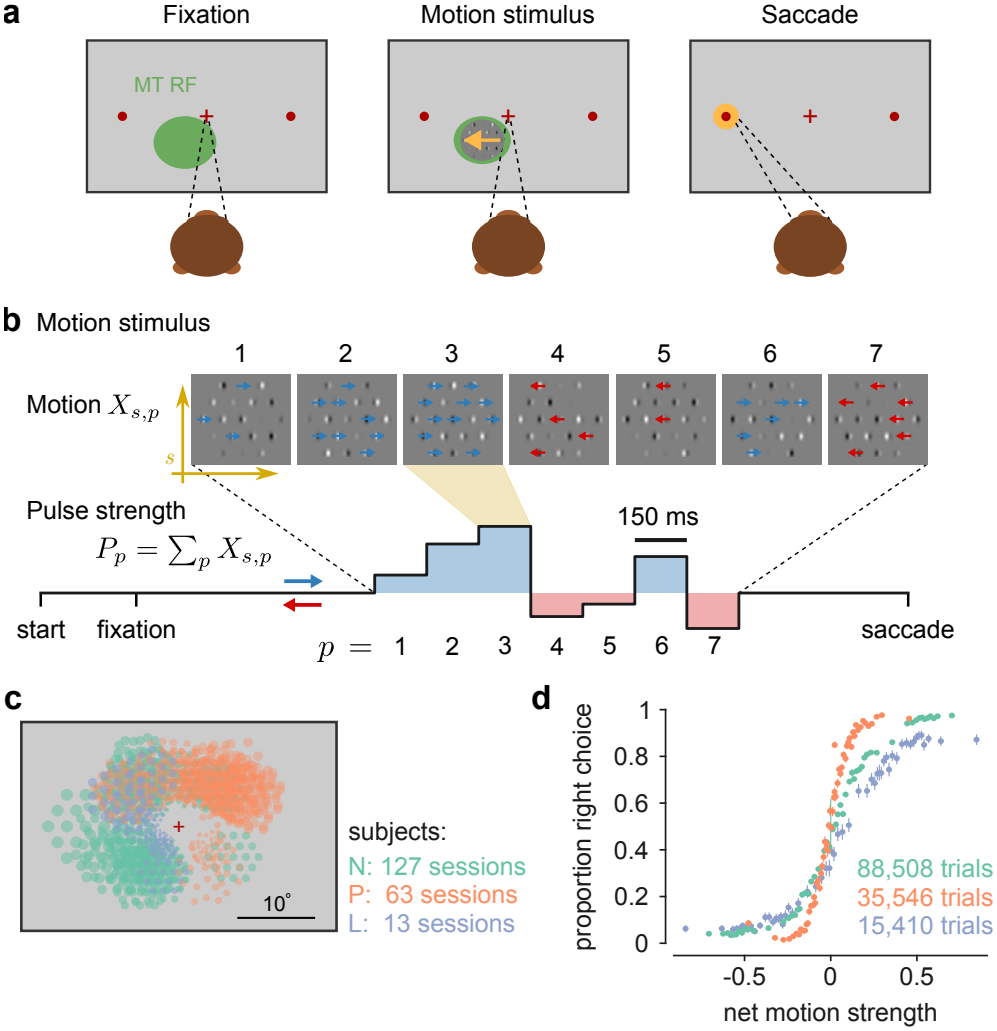
Experimental setup: a spatiotemporally controlled motion discrimination task. **(a)** Monkeys fixate on the center of the screen (fovea, red cross) and observe an array of Gabor patches. At the end of stimulus, they reported their choice about the net direction of motion with a saccadic eye movement (dashed lines) to a target (yellow). In electrophysiology sessions, the motion stimulus is placed within the receptive fields of recorded MT neurons (green). **(b)** Motion stimuli were composed of a grid of 19-35 Gabor patches (hexagonal in the 19-Gabor case), which could either drift towards one of two targets located in opposite directions (blue/red arrows) or flicker in 7 consecutive motion pulses, each lasting 150 ms. The number and location of drifting Gabors in each motion pulse is controlled experimentally. The stimulus can be summarized in a spatiotemporal signed motion matrix **X**, that determines motion direction at each Gabor-grid location *s* for each temporal pulse *p* (*X_s_*_,*p*_ = −1 for leftward movement, *X_s_*_,*p*_ = 1 for rightward movement, and *X_s_*_,*p*_ = 0 for flickering). The number of drifting Gabor elements determines the net motion evidence (pulse strength *P_t_*) of each pulse. Black line: *P_p_* for the example stimulus with fixation and saccade timings. Shaded area represents the sign of *P_p_* for each pulse in the example stimulus. **(c)** Location of the Gabor patches presented to each monkey during all sessions (n = 203) of the task analyzed here, relative to the fixation point (red cross, center of the screen). Each dot corresponds to a Gabor location in at least one session of the experiment and colors indicate the monkey that performed that session. **(d)** Proportion of rightward choices as a function of net motion strength (average pulse strength across all pulses in the trial) for each monkey, binned into 60 evenly-spaced quantiles. Error bars indicate ±1 s.e.p. (n = 88508 trials for monkey N; 35546 trials of P; and 15410 trials for L).

Monkeys’ choices during the task show classical sigmoidal dependence on net motion strength, when analyzed with a classical logistic regression (Fig. 2d; Yates et al. 2017). At a first glance, we did not observe a significant change in psychophysical performance related to the location of the stimulus grid on the visual field, relative to the fixation point (see Suppl. Mat. and Suppl. Fig. S1). However this analysis collapses all spatial and temporal structure of the stimulus, treating every Gabor and pulse as equally informative. To test whether monkeys are indeed integrating motion uniformly across space and time, we exploit the structure of the stimulus and tested a series of generalized unrestricted models (GUMs; Adam and Hyafil, 2020) to determine the mapping from stimulus’ spatial configuration to monkeys’ choices without assuming its shape.

### Monkeys integrate motion evidence sublinearly across space

We first asked whether a pulse’s impact on choices scaled linearly with its net strength. This model tests whether each additional drifting Gabor in a pulse adds the same amount of evidence to the subject’s decision. We used a regression model to infer the impact of each individual pulse as the product of two separable contributions: a transducer function (Wilson, 1980) capturing the weight of individual pulses as a function of the number of moving elements, and a temporal kernel describing the dynamics of accumulation of evidence over time (Fig 3a).

**Figure 3.**
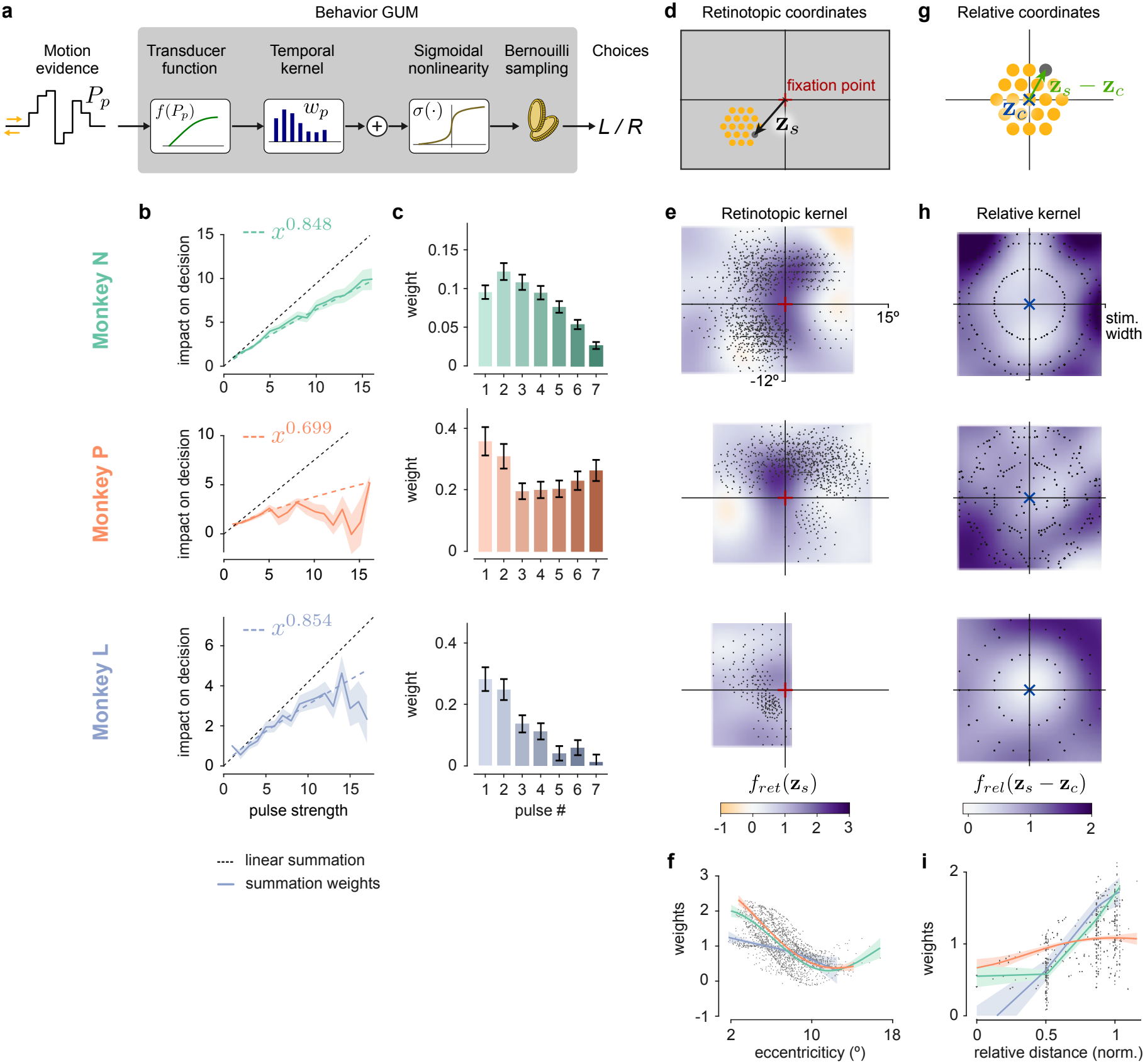
Nonlinear logistic regression models to capture spatial integration from monkeys choices. **(a-c)** Pulse integration model for monkeys’ choices. **(a)** Schematic of the generalized unrestricted model (GUM). The sequence of pulse strengths forms the input to the GUM. The transducer function captures the weight given to each pulse *p* as a function of the motion strength *P_p_* it delivered. The weighted, spatially integrated pulse is modulated by a temporal kernel and the output is then passed through a sigmoidal nonlinearity to generate a probability from which choices are generated through a Bernoulli process. See Methods for full description. **(b)** Impact of individual motion pulses on subject’s choice as a function of pulse strength *P_p_*, for each monkey (n = 77,821 trials for monkey N; 30,729 trials for monkey P; 12,332 trials for monkey L). Shaded area indicates ± the standard deviation of the posterior over the estimated weights. The dashed black line shows the corresponding linear integration curve, with pulse weight increasing proportionally with pulse strength. Dashed colored line: power law curve, with fitted exponent for each monkey depicted above each graph. **(c)** Temporal weight for each of the 7 motion pulses. Errors bar indicate ±s.t.d of weight posterior. **(d-i)** Spatiotemporal integration regression model of animal choices. Retinotopic and relative stimulus coordinates form the motion input to the spatiotemporal model. See details in Methods **(d)** Retinotopic coordinates **z***_s_* for an example stimulus location. Yellow circles represent the location of Gabor patches in the visual field. Black arrow: retinotopic coordinates **z***_s_*, relative to the fixation point (red cross), for an example Gabor (gray dot). **(e)** The retinotopic kernels *f_ret_* (**z***_s_*) predict spatial weighting map over the visual field relative to the fixation point (red cross). Each row corresponds to the monkey named to the left of (b). Black dots represent the location of Gabor patches across all sessions. **(f)** Retinotopic kernel fit with the one-dimensional spatiotemporal model, together with a summary of the two-dimensional retinotopic kernels from (e). Coloured lines: the retinotopic distance kernel for each monkey (colors as in b), predicts a weight from each Gabor based on its distance to the fixation point. Shaded area represents ±s.t.d. Dots: retinotopic weight in (e) for each Gabor, plotted against their distance to the fovea ||**z***_s_*||_2_. **(g)** Relative coordinates (**z***_s_* − **z***_c_*) for an example stimulus. Green arrow: example coordinates relative to the center of the stimulus (blue cross, **z***_c_*) for an example Gabor, computed from the retinotopic coordinates **z***_s_* of that Gabor. Axis here are relative to stimulus center. For the model results shown here, coordinates are normalized against stimulus radius for comparison between stimulus located at different eccentricities. **(h)** The relative kernels *f_rel_* (**z***_s_* − **z***_c_*) predict a spatial weighting map for each Gabor within the stimulus. Blue cross: stimulus center. **(i)** Same as panel f, for the relative kernel.

The temporal kernels captured the primacy effect along with idiosyncratic profiles characterized in previous publications (Fig. 3c, Methods and Yates et al. (2017)). The transducer function revealed a compressive effect on choices: as the pulse strength increases, responses to multiple moving Gabors add sublinearly (Fig. 3b, shown separately for each monkey). This integration curve was well captured by a power law function with a exponent below 1 for the three monkeys (Fig. 3b). Both models captured animal behavior better than the standard logistic regression model, which assumes a linear transducer (i.e., a power exponent equal to 1), as demonstrated the comparison via cross-validated loglikelihood (CVLL): for the “nonlinear summation model” ΔCVLL = 15.1, 16.4, 7.9 for monkeys N, P, L, respectively (higher values indicate improved fit), and for the power-law fit ΔCVLL = 15.1, 13.6, 5.4 for monkeys N, P, L, respectively.

We next asked whether sublinear spatial integration arises from local interactions between neighboring Gabors. Under spatial suppression (Tadin et al., 2003) or crowding (Bex et al., 2003; Whitney and Levi, 2011), the representation of motion at nearby Gabors would suppress each other when simultaneously drifting, so each additional Gabor in a pulse would add less evidence than it would on its own. This mechanism predicts a spatial pattern within the stimulus. Gabors at the center of the stimulus display have more neighbors than those at its edge, so their motion signals should be more strongly suppressed. Central Gabors should therefore carry less weight in the monkeys’ choices than peripheral ones.

### Spatial structure of the stimulus impacts choices

To test this hypothesis and more generally study how motion was integrated across the visual field, we analyzed the effect of the spatial configuration of the stimulus on choice. Specifically, we predicted both a retinotopic and a crowding effect, i.e that the impact of a drifting Gabor on the behavioral response depends on the retinal coordinates of the motion signal (Fig. 3d) and of the coordinates relative to the stimulus center (Fig. 3g). We fitted a different regression model incorporating a retinotopic *f_ret_* and a relative *f_rel_* kernels, which define the impact of each individual Gabor element on the animal’s choice as a function of its location both on the visual field, and in relationship to the other Gabors. As in previous regression models, the impact of each moving Gabor also depended on its temporal position in the stimulus sequence - we assumed separable spatial and temporal modulations.

The fitted retinotopic kernel revealed that Gabors closer to the fovea impacted behavioral responses more strongly (Fig. 3e, f; average Pearson correlation for Gabor weight against their distance to fovea *r* = −0.64, *p <* 0.001 across all monkeys). This relationship was well captured by a reciprocal function (*f* (*x*) = 6.12/*x*, *R*^2^ = 0.28 across Gabor positions in visual field). This decay of motion impact with increasing Gabor eccentricity was consistent for all three monkeys (see the Gabor weights shown for each monkey separately against distance to fovea in Suppl. Fig. S2). Since Gabor size was scaled with eccentricity, this spatial weight is unlikely to reflect differences in stimulus visibility alone.

In contrast, the relative integration kernels revealed the opposite withing-stimulus spatial effect: Gabors further from the stimulus center had higher impact on animal’s choices (Fig. 3h and i, average Pearson correlation coefficient *r* = 0.64, *p* < 0.001, shown separately for each monkey in Suppl. Fig. S2). This relationship was well fit by a linear function (*f* (*x*) = 1.30*x*, *R*^2^ = 0.37). This confirmed that the impact of each Gabor depended on the spatial context following a pattern that suggest spatial suppression (or crowding effects): since neighboring Gabors could be causing an attenuation of the perceived motion evidence in the center of the stimulus while more isolated, peripheral Gabors would receive less suppression thus having a higher impact on choices.

To further validate and summarize these Gabor-location effects, we independently fit the monkeys’ behavior by a further regression model in which the spatial weights depend on the distance to the reference point (rather than on their 2D coordinates). Figure 3f and i shows the predicted distance-based retinotopic and relative kernels for the three monkeys. Gabor weight decayed with eccentricity (Fig. 3f), while Gabors’ impact on choices increased with relative distance to stimulus center (Fig. 3i). Both effects recapitulated the observations from the previous regression model that used spatial kernels defined over two-dimensional coordinates. All spatial integration models outperformed the uniform spatial integration model for every monkey (2D spatiotemporal-relative model: ΔCVLL = 69.03, 61.0, 2.85; and 1D spatiotemporal-distance model: ΔCVLL = 43.7, 38.2, and 1.5; for monkeys N, P, L, respectively) confirming that spatial weighting of Gabors captured the underlying spatial integration mechanisms. In sum, motion discrimination is significantly affected by the spatial configuration of the stimulus due to retinotopic and crowding effects shared across all monkeys.

### Heterogenous spatial encoding of motion in area MT

These behavioral results demonstrate that motion signals are integrated non-uniformly and nonlinearly across space, with interactions between close-by, simultaneously drifting Gabors modulating the overall percept. Surround inhibition in the motion RFs of area MT has been proposed to underlie the psychophysical phenomenon of spatial suppression (Tadin et al., 2011; Tadin, 2015; Liu et al., 2016). We therefore wondered if analogous spatial effects are present at the level of stimulus representation in individual sensory neurons, or instead emerge from downstream processing. We addressed this question by looking at neural responses in two areas, each with a well-established role in motion discrimination: MT, the sensory representation of motion, and LIP, where activity reflects the decision formation (Yates et al., 2017). This comparison allows as to explore spatial effects along the sensorimotor transformation.

The activity from MT single and multi-unit ensembles (hereafter, ‘units’) was recorded from the three monkeys, whose behavior was described above, during the motion discrimination task. We selected here 210 of these MT units (covering all 47 sessions) for which a stimulus of at least 4^◦^ was placed inside their receptive field, and that were well-targetted by motion direction and location of the stimulus, imposed by selecting units with |*d*^′^| > 0.2, and with a significant peak in their temporal response to motion. The temporal properties of their responses were analyzed previously (Yates et al., 2017; Levi et al., 2023). Here, we characterized the representation of the motion stimulus in MT across both time and space (similarly to Ahrens et al. 2008; Cui et al. 2013).

We fit a Poisson regression model to each MT unit, where spiking activity depended on a spatiotemporal filtering of the instantaneous, spatially distributed motion stimulus (Fig. 4a). The spatial kernel was endowed with a Gaussian Process prior to capture the smoothness of receptive fields, and the values of hyperparameters were selected through cross-validation and variance explained of the peristimulus responses (see Methods). The spatial kernels predicted by the model provide an estimate of the spatial direction sensitivity of each unit at each Gabor location, allowing us to resolve fine spatial structure *within* MT receptive fields. The regression model also included the response to the onset and offset of the stimulus pattern (stimulus kernel) as well as the impact of the recent history of spikes from the same neuron, and a slow fluctuating drift over the scale of tens of trials. The regression model was similar to a similar model fitted on this neural dataset, with the most notable exception that this former model assumed uniform spatial integration (i.e. a flat spatial kernel; Yates et al. 2017; see Methods for the formulation of the model).

**Figure 4.**
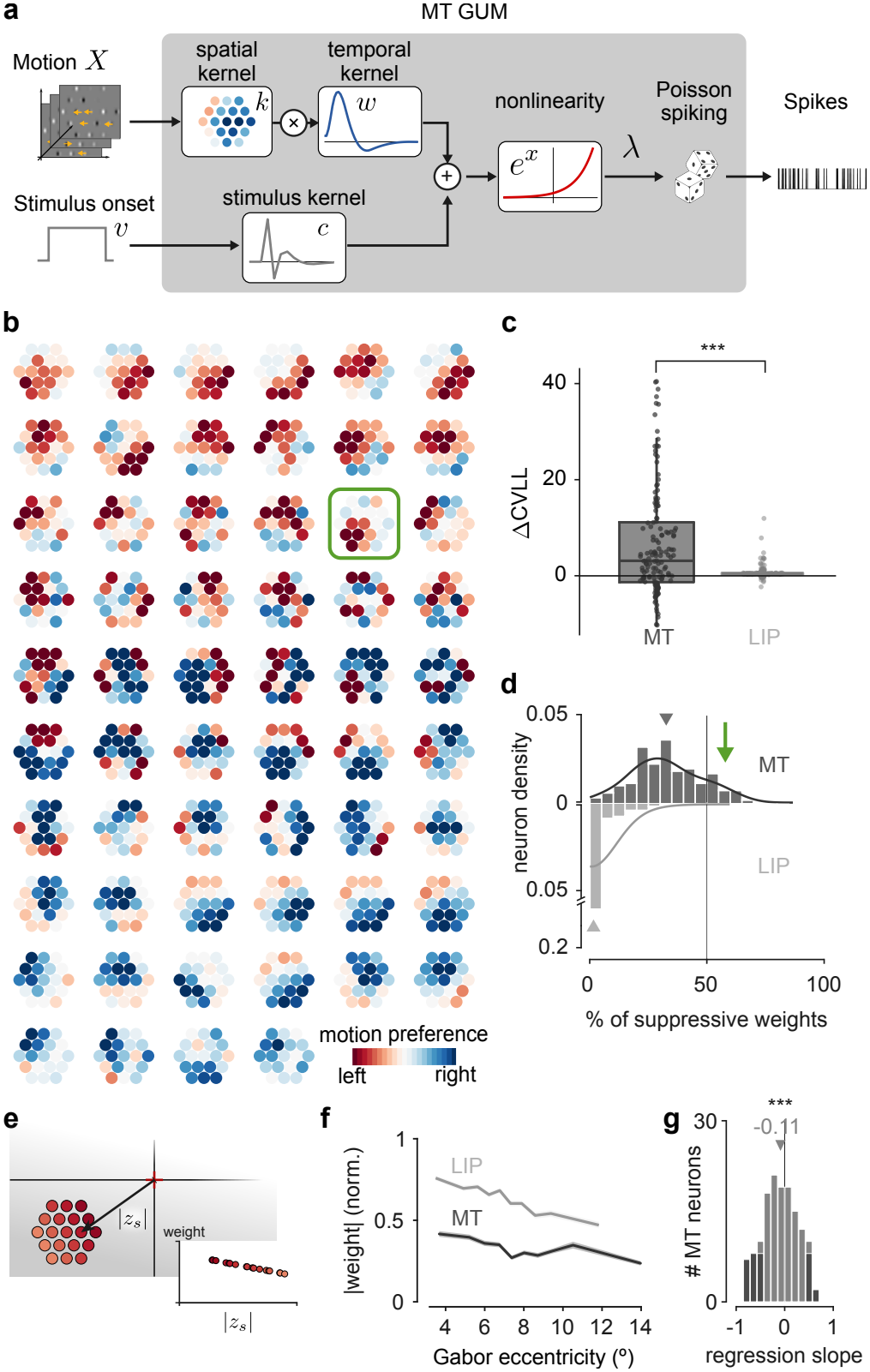
Heterogeneous spatial response profiles of MT neurons estimated with a nonlinear regression model. **(a)**Schematic of the regression model. The matrix **X** of motion evidence at each Gabor (spatial location) *s* and at each time bin *t* is convolved by the spatial **k** and temporal **w** kernels, capturing spatiotemporal integration of motion signals by each neuron. The visual-onset kernel *c* captures the impact of non-motion visual stimulation *v* (*t*) generated by stimulus contrast. Spiking history effects and slow drifts are also included but not represented here (see Methods for details). The integrated output passes through an exponential nonlinearity to produce the instantaneous rate for a Poisson spiking process. **(b)** Visualization of the spatial gain predicted for 58 representative units that were better fit by the spatiotemporal model than by the temporal-only model. Each colored dot represents the impact of a drifting Gabor. Colors indicate predicted effects of rightward movement at each location: blue for increased firing rate and red for decreased firing rate. Units are sorted from more left-preferring to more right-preferring spatial weights, and by variance in the spatial weights, so the most heterogeneous kernels are shown in the middle of the sequence. Spatial kernels were constrained to have a mean value of 1 (signed towards their preferred direction). **(c)** Relative increase in cross-validated log-likelihood of the spatial model relative to a uniform spatial integration model for MT units, and for LIP units on the same task (n = 163 units). *** p < 0.001 (unpaired t-test). **(d)** Heterogeneity of spatial weights fit to MT units compared to LIP units. For each unit, we computed the percentage of suppressive Gabors in the stimulus (i.e. locations in which motion in the preferred direction caused decreased firing rate). Histograms show the distribution of suppressive weights across MT units (n = 210, top, dark), and LIP units (n = 163, bottom, light gray). Line: probability density estimated with a normal kernel. Gray arrowheads indicate the mean for each population, and the green arrow marks the percentage of negative weights for the example neuron highlighted in (b) (green square) with 57.9% of suppressive locations. **(e)** Illustration of a synthetic spatial kernel with a linear retinotopic decay: sensitivity to motion at each Gabor location decays with its distance to fixation point (fovea). **(f-g)** MT and LIP spatial kernels reveal a retinotopic effect within single neuron RFs. **(f)** Average Gabor weight, normalized to the maximum value in each unit’s spatial kernel, as a function of distance to the fovea, averaged across all Gabor locations for the MT (dark gray, correlation *r* = −0.13) and LIP (light gray, *r* = −0.32) populations. Absolute weights were normalized to a maximum value of 1 over Gabor locations in each neuron. Distances were divided into 10 equal quantiles. Shaded area: SEM. **(g)** Distribution of per-neuron regession slopes for absolute Gabor weight against its distance to fovea (*β*_1_ in |*w_s_* | = *β*_0_ + *β*_1_*d* (*s*)). Dark grey indicates units with statistically significant regression slope (p<0.05). Arrowhead: population mean: *β*_1_ = −0.11 ± 0.5 SD. *** p < 0.001 (one-sample t-test against 0).

This model nicely reproduce the peri-stimulus response of MT neurons (Suppl. Fig. S3), as was the case for the model with uniform spatial integration (Yates et al., 2017). We explored the spatial kernels inferred for all analyzed MT units. Fig. 4b shows the spatial kernels of a subset of units representative of the range and complexity of direction tuning within receptive fields. Across the population of MT neurons, these spatial structure was diverse, with only few units showing uniform receptive fields. Most units showed significant heterogeneity in their spatial integration patterns, with responses to both their preferred and anti-preferred direction grouped in sub-domains within the area of the stimulus (Fig. 4b). Because our stimulus only probes motion along a single axis (set to the preferred direction of the units recorded during the session) the model can only estimate direction sensitivities along that orientation. Therefore, our framework cannot disambiguate whether a low spatial weight at a given location in the kernel arises from reduced motion sensitivity at that location, or from a local preferred direction misaligned with the stimulus axis. Equivalently, a negative weight could reflect either suppression by motion in the preferred direction at that location, or excitation by motion in the opposite direction. The spatial kernels could reflect a mix of these effects, both of which are different implementations of the same heterogeneity. 99% of MT units showed suppressive weights at some spatial locations for motion in their preferred direction, with 32% of Gabor locations with suppressive weights on average (Fig. 4d). Rather than the classical uniform, single-preferred-direction receptive fields, units showed sensitivity maps that resemble center-surround organization (with a peak around the center that responds maximally to motion in the neuron’s preferred direction, and a surround with decaying or negative gain in that direction), or mosaics of intermixed selectivity (Richert et al., 2013; Cui et al., 2013).

To determine whether spatial heterogeneity was specific to sensory representations, we fit the same model to units in LIP. In contrast to MT, such heterogeneity was not observed in the kernels of LIP units: 87% of the units responded exclusively to their preferred direction at all spatial locations, with the percentage of suppressive locations averaging 1.5% (Fig. 4d and Suppl. Fig. S4). This result suggests that heterogeneous spatial effects arising at the level of motion-encoding neurons in MT are mostly averaged out in the downstream representation by LIP population.

We found a retinotopic organization of the spatial kernels of individual MT units with respect to visual space (Fig. 4e-g): the spatial weight for each Gabor on individual neuron responses decayed significantly with its distance from the fovea (normalized Gabor weight to eccentricity correlation *r* = −0.13; regression slope *β* = −0.11 ± 0.5, mean ± STD across units; p<0.001, one-sample t-test). This single neuron retinotopic effect mimics the eccentricity effect observed on choices (Figure 3e-f), raising the possibility that the behavioral effect originates, at least in part, from retinotopic organization already present in the form of a sensitivity gradient in individual MT receptive fields. Notably, the more homogeneous LIP kernels showed an even stronger within-receptive field decay with eccentricity (normalized Gabor weight to eccentricity correlation *r* = −0.32) than MT. This result suggest the effect of a different mechanism not captured by within-receptive field organization in MT. One possible explanation is cortical magnification at the MT population level, i.e. an over-representation of receptive fields with low eccentricity in MT, which would generate a retinotopic gradient in the sampling of motion signals from sensory areas onto LIP. This mechanism is explored further below.

We validated our spatiotemporal model of MT responses by three complementary analyses. First, we confirmed that model simulation captured the temporal activation of MT units and its dependence on the average pulse strength over the stimulus (peri-stimulus time histograms, Suppl. Fig S3a). Second, we compared the model predictive accuracy to that of a temporal-only model that imposes uniform spatial integration. Including nonuniform spatial weighting significantly enhanced the predictive accuracy of the model in held-out trials for the majority of the units, (*p <* 0.001, paired *t*-test over the difference in CVLL against the temporal-only model across units; 161 units out of 210 showed larger CVLL with the spatiotemporal model, Fig. 4c). This improvement was not significant in the case of LIP units (paired t-test p = 0.06, paired *t*-test over the ΔCVLL against the temporal-only model across n = 163 LIP units from 2 monkeys), providing further evidence that spatial integration was uniform or close to uniform in LIP. The average gain in cross-validated loglikelihood (ΔCVLL) was 6.85 ± 12.38 (mean ± STD) for MT neurons, and 0.19 ± 1.39 for LIP neurons.

A third validation of the spatiotemporal model of MT was achieved by comparing spatial weighting profiles estimated in the model to an independent, model-free estimate of each neuron’s spatial velocity preference mapped prior to each experiment using a different protocol, in a subset of units (n = 57; Suppl. Fig. S3). Spatial receptive fields obtained by the two methods were significantly correlated across neurons (average cosine similarity *r* = 0.41, *t*-test across neurons, *p* < 0.001). The high similarity between spatial kernels obtained from different types of motion stimuli (Gabors drifting along a single direction vs. dots moving in all possible directions) with different dynamics (motion pulses vs. continuous movement), different levels of behavioral engagement (motion discrimination vs. passive viewing) and different estimation method (nonlinear regression vs spike triggered average) is remarkable. It further validates our technique for spatial kernel estimation.

Together, our results show that spatial integration within MT receptive fields is heterogeneous, composed of both excitatory and suppressive subdomains, and retinotopically organized.

### Spatial effects in choices explained by context-dependent motion integration in MT

We have unveiled three spatial effects shaping monkeys’ motion percepts: a stronger impact of motion closer to the fovea, a suppression of evidence in the center of the stimulus, and sublinear motion integration. In the final part of this study, we investigated whether these effects emerge at a sensory level (representation of motion in area MT) or at later decision stage (for example in area LIP); and whether they emerge due to feedforward connectivity shaping the receptive fields of neurons, or rather through local recurrent dynamics. Our main hypothesis was that they develop already in the population response of MT neurons due to the spatial structure of both input and recurrent connectivity.

Beyond the tuning properties of single neurons, their arrangement across the visual field, their functional connections, or the spatial extent of this interactions are also likely to shape spatial perception. We tested this idea in a neural network of MT composed of 30,000 units tuned to the same motion direction, and with receptive fields covering the visual field (Fig. 5a). Motion signals were encoded heterogeneously within the units’ receptive fields, as observed in the spatial kernels of the recorded MT units (Fig. 4b). The model architecture was informed by decades of electrophysiological studies regarding the distribution of receptive field locations and sizes in area MT, and the functional interactions between neurons.

**Figure 5.**
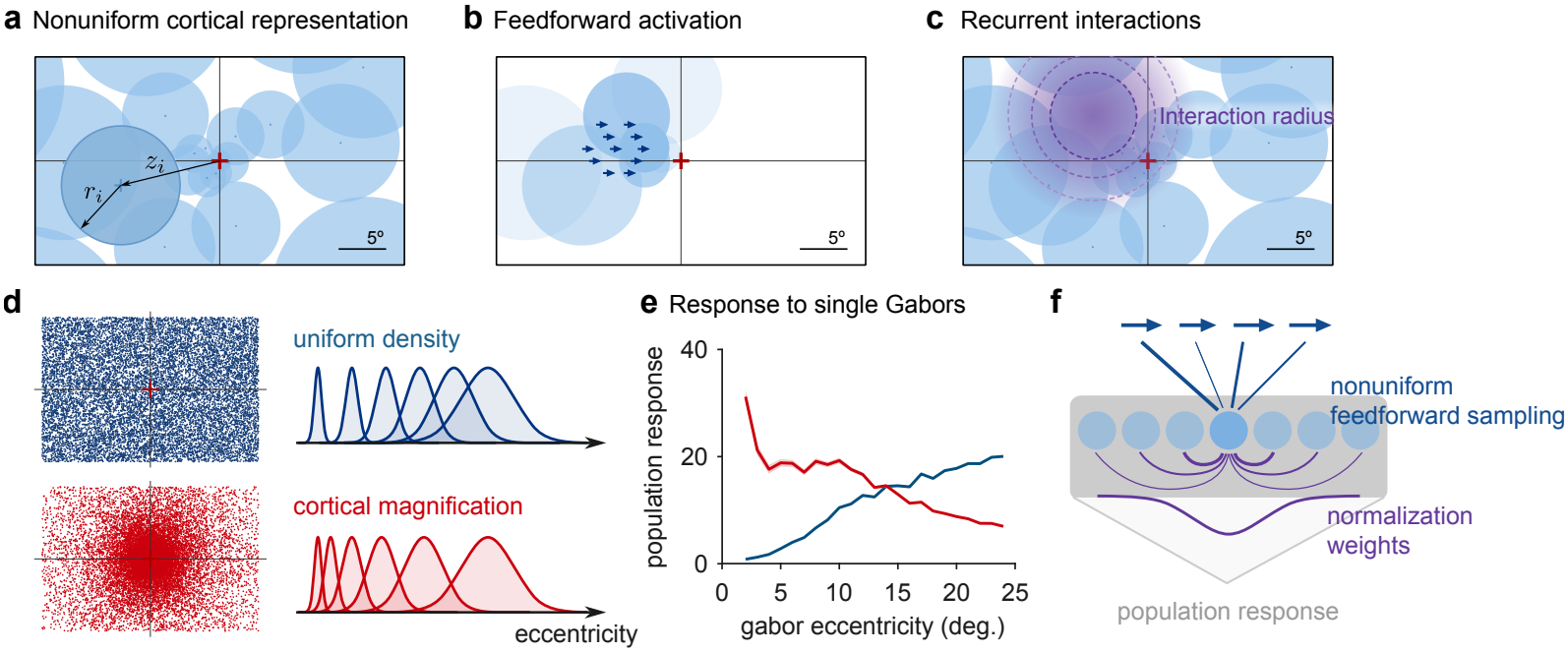
Local motion encoding across visual space in a simulated population that replicates the topographic organization of area MT. **(a)** Receptive fields of example neurons from the simulated MT population. All neurons shared the same motion direction turning. Receptive fields are approximated by a circle with center z*_i_* - i.e. eccentricity and azimuth -, and radius *r_i_* (in retinotopic coordinates), defining the area of the visual field they respond to. Radius scaled with eccentricity. Red cross: fovea. **(b)** A motion stimulus (blue arrows) triggers the response of the subset of neurons whose receptive fields cover the location of any of the individual motion signals. **(c)** Recurrent interactions are modelled by local divisive normalization: the response *R_i_* of neuron *i* is normalized by the combined response of neurons within its interaction radius *R_i_* = *A_i_* /(*σ_n_* +Σ*_j_ W_ij_ A_j_*), where neurons’ *j* contribution to the normalization factor is proportional to its distance to neuron *i* such that *W_ij_* = exp(− ||z*_i_* −z*_j_*||_2_/(*σ*_neighb_*r_i_*)^2^). **(d)** Bottom, following the cortical magnification principle (red) the mapping from visual space to cortical space is not uniform, neuron receptive fields are concentrated near the fovea, as observed in area MT of primates. Top: control network with uniform neuron density (blue), i.e. uniform mapping from cortex to retinotopic space. The left diagrams are schematics of the RF profiles over eccentricities. RF size grows with eccentricity in both populations. **(e)** Average population response to a single Gabor as a function of its eccentricity (cortical magnification, red), compared to the control with uniform RF density (blue) over 4776 Gabors from 112 stimuli (19 Gabors each) binned in 1^◦^ eccentricity bins (median 206 Gabors per bin). Lines: mean response over 1◦ bins. Shaded area: SEM. **(f)** Summary of the model: each MT unit (light blue) computes a weighted sum of its motion inputs using a nonuniform spatial kernel. Local divisive normalization includes stronger cross-inhibition between nearby neurons. Population response is taken as the sum of activations over all neurons in the population.

Notably, we introduced three key elements in the network regarding their input and interaction structure: (i) MT contains a topographic map of the visual field with cortical magnification, whereby locations close to the fovea are over-represented in MT receptive fields, while peripheral locations of the visual field are under-represented, generating a representational bias (Allman and Kass 1975; Gattass and Gross 1981; Albright et al. 1984; Albright and Desimone 1987; Maunsell and Essen 1987; Tanaka et al. 1986; Fig. 5a,d); ii) recurrent interactions linking similarly tuned neurons (Malach et al., 1997; Berezovskii and Born, 2000; Ahmed et al., 2012) are mostly suppressive (Allman et al., 1985a; Born and Tootell, 1992; Xiao et al., 1997; Pack et al., 2005); iii) these interactions have been proposed to be local, connecting units with similar yet not necessarily overlapping receptive fields, and weakening with distance (Raiguel et al. 1995; Simoncelli and Heeger 1998; Britten and Heuer 1999; Majaj et al. 2007; Fig. 5c). Nonlinearities in MT are well described by a form of competition known as divisive normalization, which captures i) and ii) (Simoncelli and Heeger, 1998; Britten and Heuer, 1999; Carandini and Heeger, 2011). We implemented it by dividing each neurons’ feedforward response by the weighted sum of the activity of a pool of neighboring neurons. The suppressive effect of one unit onto another decayed with the distance between their RF centers, following a Gaussian function whose width *σ*_neighb_ is a factor of the RF radius (Fig. 5c,f).

These network properties are good candidates to recapitulate the three behavioral signatures found in monkeys choices. First, the retinotopic bias in choices could be a simple carry over effect from cortical magnification in MT, whereby more neurons encode motion closer to the fovea (Fig. 5b). Second, sublinear spatial integration could emerge due to divisive normalization in MT leading to suppression between the representations of individual drifting Gabors. Third, the crowding effect observed for Gabors in the center of the stimulus is compatible with short-range inhibitory interactions (local divisive normalization), since representation of individual motion signals at the center of the stimulus would be more affected by normalization than that of isolated Gabors in the periphery. We therefore explored if the combined responses over the MT population, endowed with these given properties (Fig. 5f), would exhibit the three behavioral signatures found in monkeys perceptual choices. That would provide strong evidence for the MT origin of these effects, that would be carried over to the decision stage, i.e. in LIP units averaging over MT neurons with disparate receptive fields, and then to behavioral reports (as proposed in Fig. 1).

We simulated the response of the MT network to a single pulse composed of motion at either a single Gabor location, or at multiple Gabor locations arranged in the same hexagonal grid as in the original experiment. We simulated 70,000 trials in total, varying the perifoveal location of the stimulus, and collected the population response as the summed activity of all units. To test which network properties give rise to each behavioral signature of spatial integration, we compared the full network with alternative (control) networks in which a single property was altered. As a control of cortical magnification we replace it with uniform density of RFs (Fig. 5d). Additionally, we changed the extent of the divisive interactions *σ*_neighb_ or removed them altogether. Crucially, apart from the semi-saturation constant *σ_n_* setting the strength of divisive normalization (the larger the parameter, the weaker the impact of normalization) the majority of model parameters were derived from the existing literature (see Supp. Table S1).

We first looked at the how the linear feedforward response of the populatio to a single drifting Gabor depended on the location of that Gabor in the visual field. As expected, neurons across the population represented more strongly motion closer to the fovea (Fig. 5e), replicating the retinotopic effect observed in monkeys choices. The control network with uniform density of receptive fields centers showed the opposite trend, linking this effect directly to cortical magnification (Fig. 5e). This bias towards motion close to the fovea was present despite two properties pushing towards the opposite effect: larger RF sizes in the periphery of the visual field Albright and Desimone 1987, and larger size of the Gabor stimulus at the periphery (as present in the original experiment).

We then looked at nonlinear spatial integration for stimuli composed of multiple drifting Gabors. We regressed the population response in each trial against the stimulus configuration with a regression model equivalent to the model used for choices, and recovered spatial kernels directly comparable to the behavioral ones (Figure 3). The regression on population responses revealed sublinear spatial integration of motion signals. The effect was absent in the control network with independent, linear neurons (i.e. without divisive normalization), confirming that sublinear summation depended on normalization, as predicted (Fig. 6c). It did not depend on the spatial extent of the normalization pool since a global pool (*σ*_neighb_ ≫ RF radius) and a local (*σ*_neighb_ ∼ RF radius) pool produced similar summation exponents. The summation exponent was controlled by the semi-saturation constant *σ_n_*, which we calibrated to match the range of summation exponents measured in the monkeys (Fig. 6c).

**Figure 6.**
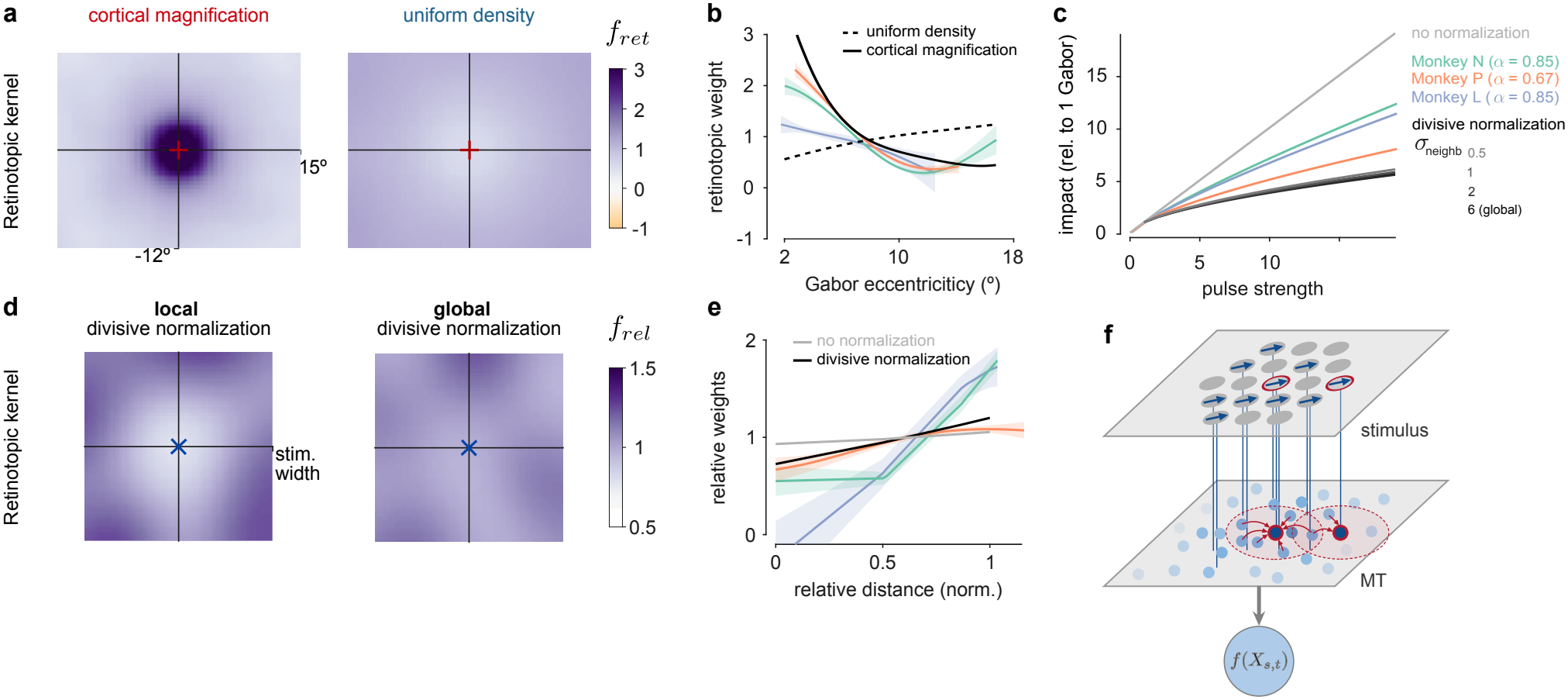
Cortical organization and interactions in MT explains behavioral effects in motion discrimination. **(a)** Effect of cortical magnification (left) on the population retinotopic weighting of motion, compared to a control with uniform RF density (right). The retinotopic kernel *f_ret_* captures the sensitivity of the population response to each motion signal as a function of its retinotopic coordinates. **(b)** Impact of moving Gabors on response as a function of the distance of the Gabor to the fovea for simulated MT population response (solid black line) compared to the uniform receptive field-density control (dotted black line), and to the impact on monkeys choices (colored lines; same as Fig. 3f). **(c)** Impact of individual motion pulses on response as a function of the pulse’s motion strength, fit with a power law function for monkeys’ choices (colored lines) and to the population response of the simulated network with either no normalization (solid grey line) or divisive normalization at different interaction radii (*σ_neig_*_ℎ*b*_). Impact is expressed relative to the impact of a single-Gabor pulse. **(d)** Effect of local normalization (*σ_neig_*_ℎ*b*_ = 1; left) on the population within-stimulus weighting, compared to a network with global divisive normalization (*σ_neig_*_ℎ*b*_ = 6; right). The relative kernel *f*_rel_(**z***_s_* − **z***_c_*) captures the impact of each Gabor on population responses as a function of distance from the stimulus center **z***_c_*. **(e)** Impact of moving Gabors on response as a function of their relative distance to stimulus center for simulated MT population response under local divisive normalization (solid black line), compared to a population without divisive interactions (solid grey line). **(f)** Diagram of the divisive normalization effect in MT neurons: the retinotopic location of the stimulus defines the input to MT neurons. Local interactions between nearby neurons generate stronger suppression of coactive Gabors closer to the center of the stimulus, while Gabors towards the periphery of the stimulus drive neurons with less active neighbors, therefore generating a gradient of activations within the stimulus.

The network with cortical magnification and local divisive normalization also reproduced both of the spatial effects observed in behavior, namely retinotopic kernel with a strong foveal bias (Fig. 6a, b), as well the crowding effect with reduced impact of motion at Gabors at the center of the stimulus(Fig. 6d, e). Both of these spatial effects match those estimated by the behavioral regression and fall within the variability observed between monkeys (Fig. 6b, e).

The mechanism behind the crowding effect is further illustrated in Figure 6f: areas with higher Gabor density are encoded by neurons with co-active neighbors, and thus more suppressed relative to more isolated (peripheral) Gabors. This suggests that, as if we widen the extent of the normalization neighborhood in the network, the gradient should weaken, as normalization will recruit a larger pool of neurons. By systematically varying the standard deviation of the Gaussian normalization neighborhood (Fig. 5c), we confirmed the slope of the relative effect decreased with *σ*_neighb_ (Suppl. Fig. S5f, g). When normalization was global instead of local, the crowding effect vanished completely, as predicted. By contrast, local divisive normalization reproduced the crowding effect even in the absence of cortical magnification (Suppl. Fig. S5b-d, g).

In summary, our network simulations suggest that the spatial integration effects unveiled in monkeys choice patterns may all emerge at MT population response. Namely, the retinotopic bias may be due to cortical magnification; the sublinear integration may arise due to suppressive interactions in the form of divisive normalization; the crowding effect may reflect the span of these suppressive interactions.

## DISCUSSION

Our study combined regression analysis of behavioral and spiking activity as well as artificial neural network simulations to understand how network properties in sensory areas shape perception in non-human primates, with a special focus on spatial integration of motion signals in area MT. The network architecture was constrained by known physiological and functional properties of area MT together with our results regarding MT activity in the motion discrimination task. First, we observed a larger impact of motion closer to the fovea on choices, which was largely explained in the network by a larger density of receptive fields closer to the fovea, a phenomenon known as cortical magnification. Second, divisive normalization between MT neurons explained the sublinear spatial summation of drifting Gabors on motion choices. Third, the localized nature of these divisive interactions in a neighborhood around the neurons’ RFs led to a crowding effect whereby motion signals surrounded by other motion signals had lesser overall impact on the choice. The homogeneous spatial kernels estimated in LIP neurons are consistent with spatial effects arising at sensory stages: motion evidence reaches LIP already integrated across space. These findings suggest that the spatial integration effects observed in behavior largely arise at the representation of the stimulus in populations of visual cortex, rather than in downstream areas that read out sensory information and transform it into a decision.

Much of what we know about spatial integration of motion comes from studies probing perceptual thresholds for a single drifting Gabor patch of varying size (Tadin et al., 2003; Melnick et al., 2013), or dot-motion stimuli (Downing and Movshon, 1989; Watamaniuk and Sekuler, 1992), both of which offer limited access to the contribution of motion at individual locations. These studies observed sublinear integration for high-contrast stimuli as larger stimuli surprisingly lead to increased detection thresholds. This sublinear integration has long been attributed to suppression in sensory areas (with area MT as the prime suspect), although this link has remained mostly speculative due to the lack of studies observing suppressing effects jointly in the behavior and neural activity. Moreover, the nature of the stimuli (a single motion stimulus of varying size) prevents from dissecting the interactions between motion signals at different locations (Tadin, 2015; Van Doorn and Koenderink, 1984). Motion in random-dot stimuli is integrated over large regions of space (Downing and Movshon, 1989; Watamaniuk and Sekuler, 1992), but these studies manipulate aperture size or noise, and do not estimate how motion at individual locations contributes to the choice. A similar approach to the current study was followed by Mukherjee et al. (2017) and Knöll et al. (2018). Both studies inferred linear spatiotemporal filters for global motion from gaze movements, in humans and monkeys, either during smooth pursuit of movement or while tracking the field of expansion of the optic flow. Consistent with our results, both studies observed a stronger weighting of foveal motion across species, as biases in sensitivity within the stimulus aperture. Our approach extends these observations by estimating spatial weighting directly from perceptual choices, and by capturing suppressive interactions between motion signals.

As in these two studies, our framework treats the weighting of motion across space and across time as separable: the contribution of each motion signal to a response is the product of a spatial weight and a temporal weight. The stimulus, specifically designed for reverse-correlation analysis (Yates et al., 2017) makes this decomposition between spatial and temporal integration possible, because motion strength is independently controlled across both dimensions. These two integrative processes take place largely sequentially along the sensorimotor transformation (Fig. 1). Our results further validate this framework: spatial integration takes place in sensory populations such as MT, which represent instantaneous motion, followed by temporal integration of these spatially integrated signals in downstream decision-related areas such as LIP (Yates et al., 2017). Accordingly, spatial kernels were heterogenous in MT units and nearly uniform in LIP units; whereas temporal kernels were short-lived (around 200-300 ms) in MT units, and sustained in LIP units. At a shorter time scale, spatial and temporal integration may not be completely separable in MT dynamics. Indeed, excitation and suppression dynamics likely follow different timescales in MT neurons, with suppression often delayed relative to the excitatory response (Perge et al., 2005; Zaksas and Pasternak, 2005; Schwabe et al., 2006; Huang et al., 2007; Cui et al., 2013). These delays of few tens of milliseconds are short relative to our motion pulses in the stimuli, so they can be disregarded at single pulse timescale, which corresponds with the snapshot simulated in the population model. Nevertheless, our approximation cannot capture temporal modulation of spatial weights at a slower time scale, that could arise due to slow location-specific aftereffects or changes in spatial attention within stimulus presentation. Our framework also assumed that the crowding effect does not strongly depend on eccentricity.

Our results provide evidence for fine substructure within the RFs of MT units during active decision making task. The literature of responses to motion in MT describes a variety of spatial modulation effects in this area, mostly studied during passive viewing: from classical center-surround functions (Allman et al., 1985b,a; Tanaka et al., 1986; Raiguel et al., 1995; Xiao et al., 1997), to fine within RF substructure (Womelsdorf et al., 2006; Hunter and Born, 2011; Cui et al., 2013; Richert et al., 2013), and context-dependent suppression or facilitation (Pack et al., 2005; Huang et al., 2007; Hunter and Born, 2011; Tsui and Pack, 2011). The heterogeneous spatial substructure estimated here could reflect a combination of these suppressive profiles, including nonlinear interactions that a linear kernel can only approximate. In our simulations, model neurons weighted their inputs heterogeneously across space, as predicted by the regression analysis. Although we did not find a behavioral link of this heterogeneity of suppression, it could instead be functionally useful for higher order visual computations, such as detecting speed gradients or three-dimensional motion patterns (Nishimoto and Gallant, 2011; Cui et al., 2013). Relatedly, it was recently proposed that the diversity of suppression and facilitation effects in MT arises as a consequence of neurons solving causal inference over the reference frame of motion (Lengyel et al., 2025).

Divisive normalization has been proposed as a canonical computation in sensory cortex. It captures sublinear integration as observed in neurons in area MT and other sensory areas (Simoncelli and Heeger, 1998; Rust et al., 2006; Carandini and Heeger, 2011; Ni et al., 2012). Most models focused on its implementation across direction tuning at the same visual field location. Our study proposes that the same circuit property also acts across space, between neurons that code for the same direction but have different (partially overlapping) receptive fields, and links this interaction to perceptual choices. Such recurrent interactions would shape spatial tuning by determining how MT neurons respond to multiple motion signals beyond their feedforward input connectivity from V1. Spatial summation is indeed highly nonlinear in MT, with stimuli affecting the responses of neurons outside their RFs (Born and Tootell, 1992; Britten and Heuer, 1999; Majaj et al., 2007; Schallmo et al., 2018). The suppressive effects found in our regression analyses of MT units, as well as previous studies, may well be a by-product of these interactions between MT neurons (Rubin et al., 2015; Liu et al., 2018). Our network simulations used local interactions extending beyond a neuron’s RF (specifically, a Gaussian-shaped divisive pool with standard deviation of a RF radius), as observed in MT responses (Britten and Heuer, 1999). We found that this spatial scale was necessary to capture the crowding effect over neighbouring motion signals observed in perceptual decisions.

Noise correlations have been proposed as alternative explanation for the behavioral sublinearity: correlated variability between sensory neurons limits the information encoded by the population, which could generate the sublinear summation effect on choices (Zohary et al., 1994; Moreno-Bote et al., 2014; Liu et al., 2016). We propose that both phenomena could arise from the same property: the extra-RF interactions implemented through normalization could shape the correlations across across neural responses, on top of leading to sublinear integration.

Our results link spatial effects of motion discrimination to established properties of motion integration in sensory neurons. However, this analysis cannot identify whether these properties directly arise at MT neurons, or are inherited from upstream visual regions. The signatures of normalization, as well as the cortical magnification effect we implemented, are also observed in V1 and could generate similar perceptual effects, a hypothesis that we do not test here.

Standard models of perceptual decisions have often focused on motion stimuli, but used net motion coherence as the evidence, assuming uniform weighting across space (Kiani et al., 2008; Wang, 2002; Wimmer et al., 2015). In contrast, we found that the relationship between spatially distributed motion signals motion signals and instantaneous evidence is not linear nor uniform. Rather, this tranformation depends on the spatial configuration of the stimulus, due to a variety of nonlinear spatial integration effects, namely: retinotopic bias, sublinear integration and crowding effects. We anticipate that models of behavior and neural activity in decision-related areas would better capture experimental data if they would include these spatial integration effects. Quantifying these effects may be more challenging in stimuli such as random dot kinetograms compared to the motion pulse stimuli used here where the motion signal can be experimentally controlled across space and time, as we have previously noted (Yates et al., 2017; Hyafil et al., 2022). Adding motion pulses at specific locations to the kinetogram may help understand spatial integration properties for this popular class of motion stimuli (Huk and Shadlen, 2005).

Bridging physiological properties of sensory neurons to their impact of perception is a challenging endeavour, due to the complexity of interacting mechanisms at the scales of single neurons and networks. Here, combining detailed analysis of behavior and spiking activity in a motion discrimination task with large scale simulations of a MT-like network, we have identified three features of spatial integration of motion signals whose source likely resides in MT population encoding. Visual evidence is spatially distributed in natural scenes, and responses in visual cortex during natural vision reflect nonlinear computations (David and Gallant, 2005; Nishimoto and Gallant, 2011). Our results predict that nonlinearities in sensory encoding, which are usually studied separately from behavior, are likely to impact perceptual choices in natural contexts.

## METHODS

### Experimental paradigm

Full experimental details for the dataset can be found in Katz et al. (2016); Yates et al. (2017); Levi et al. (2023). Importantly, the data presented in Levi et al. (2023), contains experiments performed under different temporal conditions. For this work, we used only data from macaque monkeys and flat-stimulus temporal conditions, which were the first sessions performed by the subjects. All data include neural and behavioral data from the same experimental task, stimulus, and species, acquired in the Huk’s lab at the University of Texas, Austin (USA).

### Subjects

The experiments were performed on three expert, adult rhesus macaque monkeys, 2 male (referred to as P, aged 14; and L, 6), and one female (N, 10 and 11 years old in two separate blocks of recordings). All procedures were performed in accordance with US National Institutes of Health guidelines and Institutional Animal Care and Use Committee at the University of Texas at Austin.

### Motion stimulus

Subjects performed a motion discrimination task requiring integration of motion information across space and time, reporting their decision with a saccade to one of two peripheral targets. Full trial structure and timings are described in Yates et al. (2017); Levi et al. (2023) and summarized in Fig. 2a and b.

The stimulus consisted of a set of 19-35 small Gabor patches, whose number and location stayed constant across trials of a given session. The majority of the sessions analyzed here used a hexagonal grid of 19 patches, and thus this format is used hereafter to represent the stimulus (Fig. 3b). Motion evidence was presented by varying the phase of the cosine-wave carriers of a subset the Gabors across time. Gabor patches could drift towards two opposite directions, or counter-phase flicker (no net motion Gabors). Motion strength was controlled in each pulse by the number of drifting Gabors, with remaining Gabors flickering. Spatial frequency was set to 0.8–0.9 cycles/^◦^, and temporal frequency to 5 (monkey N), 6 (monkey L), or 7 Hz (monkey P), yielding drift velocities of 5.55, 6.66, and 7.78^◦^/s, respectively, matching the approximate peak sensitivity of MT neurons (Bair and Movshon, 2004). We defined motion evidence of a single Gabor at location *s* and pulse *p* as *X_s_*_,*p*_ = −1 for motion towards the left target, *X_s_*_,*p*_ = 1 for motion towards the right target and *X_s_*_,*p*_ = 0 for flickering Gabors.

#### Spatial configuration of the stimulus

In each session, the stimulus was centered on the receptive fields of the recorded MT units, with overall stimulus size scaled by eccentricity to match the average RF size at that location (stimulus eccentricities ranged 2.8^◦^–12^◦^, corresponding to stimulus sizes of 2^◦^–9^◦^). For the single neuron analysis, only sessions with stimulus width ≥ 4^◦^ were included, to avoid comparing spatial properties between units with too different scales. The width (standard deviation) of individual Gabors was similarly scaled to 0.1×stimulus eccentricity, to match the average RF size of V1 neurons Van Essen et al. (1984) at that eccentricity while avoiding overlap between Gabors.

#### Pulse strength

Each stimulus presentation consisted of 7 consecutive, independent motion pulses of 150 ms each. Pulse motion strength *P_p_* = Σ*_s_ X_s_*_,*p*_ was defined by the number of Gabor patches drifting coherently in one of the two possible directions, signed by the direction of motion. Pulse strength and direction (*P_p_*) was drawn from a Gaussian distribution *Z_p_* ∼ *N* (*μ*, *ν*), *P_p_* = round *Z_p_*, where *μ* and *ν* were fixed for each trial. Net trial motion coherence was defined as the signed motion evidence averaged across all Gabor elements *s* and all pulses *p* within trial *i*:

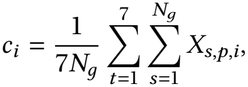

where *N_g_* is the number of Gabor elements for that session.

### Electrophysiology and unit RF mapping

Recordings were made in area MT (all 3 monkeys) and area LIP (2 of 3 monkeys) using intracranial multi-site linear electrode arrays (Plexon U-probe, V-probe or S-probe, 24 or 32 channels). Surgical, localization, and spike-sorting procedures are described in Yates et al. (2017); Levi et al. (2023). MT recordings comprised 10 sessions from monkey P (52 units), 24 from monkey N (150 units), and 13 from monkey L (129 units). LIP recordings comprised 18 sessions from monkey P (64 units), and 20 from monkey N (136 units). Single neuron analyses included only units sensitive to the presented motion direction (|*d*^′^| ≥ 2), computed using *d*^′^ during motion in trials with maximal absolute value of coherence. Each unit’s preferred direction was defined based on the sign of the *d*^′^.

### MT and LIP mapping

Previous to each session, the receptive fields of MT and LIP units were hand mapped with a moving dot stimulus, and the location and motion orientation that triggered the highest response on the maximum number of units was chosen for the Gabor grid. Additionally, the activity a subset of 57 MT neurons RFs was recorded under a different protocol preceding the motion discrimination task. In this protocol, a dynamic flowfield stimulus was presented, and the spike-triggered average velocity was computed at all spatial locations, yielding a spatial map of local motion direction sensitivity over the units RF.

### Regression of behavioral and neural data

All behavioral data were analyzed with different versions of Generalized Unrestricted Models (GUMs) (Adam and Hyafil, 2020), an extension of GLMs which allows to design flexible models and regress nonlinear contributions of the regressors onto the dependent variable. Analyses were made in Matlab (The Mathworks) using the GUM toolbox, publicly available online at https://github.com/ahyafil/gum. For each model, the corresponding hyperparameters were fitted using expectation maximization algorithm (EM, excecpt for some exceptions described below) and posterior distribution of weights were inferred using the Laplace approximation. Figures report the mean and standard deviations of these Gaussian approximate posteriors. Psychometric fits (Fig. 2d), were fitted using Matlab’s fitglm function.

### Model evaluation and comparison

All models were evaluated by cross-validated log-likelihood (CVLL) on a held-out 20% test set (20% trials per session), computed as Bernoulli log-likelihood (behavioral models) and Poisson log-likelihood (neural models). All model comparisons used change in CVLL (ΔCVLL) relative to the corresponding null (uniform spatial integration) model. Plots in Fig. 6 correspond to inference over the full datasets. Units were considered well-targeted (motion-driven) if their fitted temporal kernel peak exceeded 0.03 within 1 - 400 ms post-onset.

### Behavioral encoding models

To characterize the integration strategy of each monkey, we modelled binary choices as a function of the spatiotemporal motion evidence **X** using a GUM with a Bernoulli distribution and logistic link function *p_i_* (*r*) = *σ*(*ρ*(**X***_i_*)), where *p_i_* (*r*) is the probability of taking a right choice in trial *i*. We fit choices to a set of models of the form

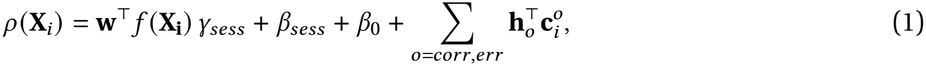

where models differ only in the definition of the stimulus impact function *f* (**X**), which specifies how motion is integrated across Gabors. All models included a temporal weighting kernel **w** that defines the weight *w_p_* given to each pulse *p* in the sequence; a session-dependent modulation gain *γ_sess_*, to capture slow changes in stimulus sensitivity across sessions (constrained to have mean 1 across sessions); a session-wise lateral bias *β_sess_* (constrained to sum to zero across sessions for identifiability), a global lateral bias *β*_0_, and two choice-history terms defined over the signed choices **c***_i_^o^* = ± 1 on the 50 previous correct (**h***_i_^corr^*), and error (**h***_i_^err^*) trials. Choice-history regressors were defined using 5 exponential basis functions *φ* over previous trials *j* such that: 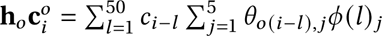. We used a total of 88508 trials from 127decision making sessions for monkey N; 35546 from 63sessions for monkey P; 15410 trials from 13sessions for monkey L.

Under the (null) uniform integration model, all Gabors are summed uniformly across space such that *f* (**X***_i_*) = **P**. Where **P** is the pulse strength such that *P_p_* = Σ*_p_ X_s_*_,*p*_ for pulse *p*. The nonlinear summation model is an extension of the uniform integration model that relaxed the assumption that motion evidence is summed linearly across Gabors. The impact of motion pulses onto choices is modelled with a nonparametric function *f* (**X**) = *f* (**P**), constrained as an odd function to enforce symmetry between the two motion directions. To quantify this non-linearity, we introduced a further model (the power law model) where *f* was parametrized as *f* (**X***_i_*) = **P***^α^*, with *α* a fitted hyperparameter.

To further characterize how the spatial configuration of the stimulus impacts perceptual choices, we defined *f* (**X**) as a saptial function over the space of Gabor coordinates. This spatial function is composed of two multiplicative functions that captured the effect of eccentricity and local spatial context, respectively:

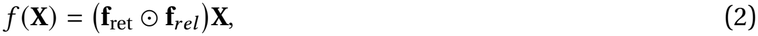

where ⊙ is the element-wise product. *f*_ret_ is a continuous function defined over Gabors’ position relative to the fixation point **z***_s_* (retinotopic coordinates, Fig. 3d), while *f_rel_* is defined over Gabors’ normalized position relative to center of the Gabor stimulus **z̃***_s_* = **z***_s_* − **z***_c_* (Fig. 3g). Both kernels were modelled with Gaussian process (GP) priors (squared exponential covariance GP), and were constrained to have mean 1 over all Gabors for identifiability. The hyperparameters of the GP prior (defining length scale and amplitude) were fit separately for each monkey with the EM algorithm.

The distance-based spatiotemporal model is the one-dimensional version of the full spatiotemporal model, with the constraint that the spatial kernels are radially symmetric. Spatial kernels were defined over scalar Euclidean distances: eccentricity *d*_ret_ = || **z***_s_*||_2_ for the retinotopic kernel, and relative distance to stimulus center *d*_ret_ =||**z***_s_* − **z***_c_*||_2_ for the relative kernel. This model was fit and crossvalidated independently to the 2D model.

We fit the uniform integration model to each monkey first and used it as reference both for initializing the weights, defining the value of shared hyperparameters (which were mantained across models), and for evaluating the goodness of fit of more complex models. All model weights were estimated independently for each monkey by Laplace-approximate maximum a posteriori (MAP) estimation as described in Adam and Hyafil (2020), with the exception of the power law integration model. In this case temporal weights and biases were inherited from the uniform model, and fitting consisted in learning the value of the exponent *α* hyperparameter, which was fit by maximizing CVLL via gradient estimation, using 10-fold, 20% crossvalidation on the training set.

### Single neuron encoding model

Each neuron’s spike train **r**, binned at 15 ms, was modeled as a Poisson process **r** ∼ Poisson(Δ*t* ***λ***), with instantaneous rate *λ_t_* given by:

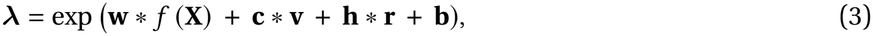

where ∗ denotes convolution in time, and *f* is the drive from the instantaneous, spatially distributed motion evidence **X**, which takes different forms in the each of the models fitted. The temporal kernel **w** captures how each motion pulse affects the firing rate over the following 1.5 s. **c** represents two kernels: one aligned to the 0– 500 ms window following stimulus onset to capture the units’ transient and plateau response to the non-motion visual stimulation **v** (defined as a boxcar function spanning stimulus duration), and another one aligned to the 0–500ms after stimulus offset, added to capture the associated decay in firing rate after the stimulus finishes. **h** is the spiking history kernel, defined over the neuron’s own previous (15–200 ms, before the current time bin) spikes counts **r**; and *b* captures trial-to-trial fluctuations in excitability. Temporal kernels (**w**, **c**, **h**) were defined on a 10-dimensional raised-cosine basis (Pillow et al., 2008), with weights regularized with an L2 prior, and **b** was parametrized with Fourier basis functions.

The null (temporal-only) model assumed uniform spatial integration: *f* (**X**) = **P** The full spatiotemporal model estimates a spatial-dependent gain **k** over Gabor locations such that *f* (**X**) = **kX**, where **kX** is the spatially weighted motion signal at each time bin. The impact of the spatiotemporal motion evidence onto neurons’ firing rate is then constrained to teh separable product of the spatial **k** and temporal **w** kernels. The spatial kernel **k** was constrained through a squared exponential GP prior and mean 1 over Gabor locations (with hypeparameters described below). Additionally, we fit two models that relax the linear constrain on *f*, testing nonlinear summation of Gabors. In the summation model *f* is fit with a nonparametric odd function *f* (**X**) = *g*(**P**) that describes the impact on firing of each categorical pulse strength. Similarly to the behavioral models, we quantified this nonlinearity with a power law model where *f* was parametrized as *f* (**X**) = **P***^α^*, with *α* a fitted hyperparameter. Only units from sessions with stimulus width ≥ 4^◦^ and |*d*^′^| ≥ 0.2 were fit with this model This yielded 210 total MT units (122 N, 44 P, 44 L), and 163 LIP units (106 N, 57 P).

#### Single-neuron fitting

Hyperparameters were selected at the population level, and weights were inferred independently for each unit via Laplace-approximate MAP estimation (IRLS), using the training set (80% of trials per session). First, the parameters defining the temporal shift of the raised cosine basis functions of **w** and **c** relative to each event were selected through a grid search, maximizing the average variance explained of the peristimulus time histogram (PSTH). These hypeparameter was selected for in the null model and kept common to all models. With the temporal hyperparameters fixed, another grid search was performed over the spatial kernels’ **k** hyperparameters of the squared exponential GP prior (length scale, and log variance), scored by CVLL in units with a reliable motion response. PSTH explained variance was comparable across candidate spatial hyperparameters. The remaining hyperparameters were fit using the expectation-maximization (EM) algorithm. The same procedure was applied to the fit the hypeparameters for the MT and LIP populations separately.

#### PSTH

For each neuron, we compared its recorded PSTH to a PSTH computed with the spikes from the simulated model. Simulations were generated by sampling a spike train from the predicted Poisson rate in each trial (see eq. 3), with the corresponding weights for that unit. Data and model spike trains were binned in 15 ms bins and smoothed with a moving average filter. The average pulse strengths on each trial, relative to the neuron’s preferred choice direction, were grouped into four quartiles for each choice. Model and data PSTHs were normalized to each neuron’s own dynamic range and averaged across the population. Model fit quality was summarized as the fraction of variance in the trial-averaged, choice/coherence-grouped PSTH explained by the model, averaged across neurons (mean ± STD).

### MT spatial kernel validation

A subset of MT units’ RFs (57 units) had also been hand-mapped using a dynamic dot flow field stimulus (Mineault et al., 2012; Cui et al., 2013) in a separate experiment, previous to the decision making task. For these units, the spike-triggered average velocity at a grid of spatial locations around the within and around the RF was used to estimate a map of the units’ motion direction preference across space. We compared the spatial weights recovered by the encoding model against this map, to assess their similarity to an independent measurement of receptive-field structure. The direction-preference map was first projected onto the stimulus motion axis (Fig. S3) and then correlated to the spatial kernel predicted by the spatiotemporal model at the grid locations that fall within the Gabor stimulus array. We used zero-intercept correlation (equivalent to cosine similarity, bounded between −1 and 1) as a measure of RF similarity between the two maps for each unit.

### Retinotopic analysis on single unit spatial kernels

For each neuron, we took the posterior mean weight assigned by the spatial kernel to every individual Gabor location, together with that location’s Euclidean distance from the fovea (0,0). These (distance, |*w_s_* |) pairs were pooled across all Gabor locations of all neurons in a given area, then divided into 10 eccentricity quantiles of equal population size, and the mean ± SEM of |*w_s_* | was computed within each bin for figure 4f, left panel. For the per-neuron retinotopic slope, we regressed these (distance, |*w_s_* |) pairs for each individual neuron spatial kernel separately. The main population-level test was a one-sample t-test of the *β*_1_ distribution against zero across neurons (*n* = 210), testing whether spatial weight systematically declines with eccentricity within receptive fields.

### Simulated MT population model

We simulated the population response of neurons in MT to different spatial configurations of moving stimuli, using RF properties derived from the literature and our previous analyses. We probed the response of the simulated network to single temporal pulses of the 19-Gabor hexagonal grid stimulus used in the experiments, with motion along a single direction within a pulse. Specifically, we used stimuli covering the whole screen by placing their centers at evenly spaced locations between 3^◦^ and 12^◦^ of eccentricity and azimuth (to match the behavioral range). Gabor-radii and spacing scaled with eccentricity as in the experimental task. Stimulus centers were spaced by 2^◦^, yielding 112 different stimulus locations. In each *trial* the input to the neurons consisted of a random subset *P* of the 19 Gabor positions (drifting Gabors, equivalent to a single pulse of the experimental task). The number of drifting Gabors defines the pulse strength of the trail. The remaining Gabors flickered: they did not contribute to the feedforward input to the population, but we predict their counter-phase flicker activates nearby populations tuned to equivalent spatial locations but to the opposite motion direction, and therefore flickering Gabors are implemented in divisive normalization (see below). At each of the 112 stimulus locations, we drew 625 subsets without replacement from a list containing up to 50 randomly chosen combinations of drifting Gabors for each pulse strength *P*. All pulse strength values were presented for the values with 50 or fewer possible Gabor subsets (*n* = 1, 18 and 19), and the remaining trials were drawn without replacement from (*n* = 2, …, 17), for a total of 625 trials per location (70,000 in total, chosen for computational efficiency).

### RF architecture

We simulated a populations of *N* = 30000 direction-selective neurons, tuned to the input motion direction, under various receptive field and network properties. Each neuron is uniquely characterized by their RF, approximated with a circle with center position **z***_i_* = (*ε_i_*, *θ _i_*), in polar coordinates and radius *r_i_*. Unit coordinates were sampled uniformly from cortical space, with each condition differing only in the transformation from cortical coordinates *w* to eccentricity *ε*. RF azimuths *θ* were sampled uniformly in all cases. In the **uniform RF density** condition, RF density was constant per unit visual-field area (*ρ* (*ε*) ∝ *ε*). In the **cortical magnification** condition, RF centers were transformed as *ε_i_* = *e^wi^* ^/(^*^kα^*^)^ − *a* (Polimeni et al., 2006), with *a* = 10^◦^, to match the specific cortical magnification factor reported for MT in other studies (Allman and Kass, 1975; Van Essen et al., 1984; Albright et al., 1984; Maunsell and Essen, 1987). This gave *ρ*(*ε*) ∝ 1/(*ε* + *a*). Both populations covered eccentricities from 0^◦^ to 41^◦^, enclosing every stimulus. RF radius grew linearly with eccentricity, *r* (*ε*) = (4^◦^ + 0.7 *ε*)/2, close to the fit of Raiguel et al. (1995), with multiplicative Gaussian scatter (CV = 0.1). See Table S1 for a full list of model parameters and their corresponding reference.

### Feedforward responses

Because Gabors are small relative to RFs (*r_i_* ≥ 2^◦^), each Gabor was treated as a point at its centre weighted by its area. The drive from Gabor *s* to neuron *i* is the fraction of the RF covered by the Gabor, when the Gabor center fell within the RF disc, and zero otherwise. To reproduce the heterogeneous spatial sensitivity of the recorded MT units, we added to the uniform drive a heterogeneous component sampled from the same squared exponential GP used to fit the spatial kernels to MT neurons and rectified, so that the feedforward response to neuron *i* from Gabor *s* is given by

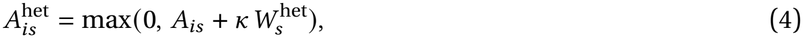

with *W_s_^het^* ∼ *GP*(*τ_h_*,*k*), where *κ* controls the strength of heterogeneity (see Suppl. Table S1). Feedforward responses were summed linearly over the input Gabors of a trial, *D_i_* = Σ*_s_ A_is_*. Response nonlinearities were generated only by normalization, as described below.

#### Divisive normalization

We use these responses to study the effect of spatial summation under different nonlinear summation models, taking into account population-level interactions in the form of divisive normalization. Under divisive normalization each neuron’s feedforward drive is divided by the sum of two inhibitory components: one from similarly tuned neurons (encoding the same preferred direction) *D*_tuned_, and second term that represents cross-inhibition from nearby cortical neurons tuned to the opposite direction *D*_flicker_. The divisive drive from the cotuned population is computed as a Gaussian-weighted sum of the responses of the neurons’ *j* with neighboring RFs: *D*_tuned_ = Σ*_j_ W_i j_A_j_*. The neighborhood weights *W_ij_* are a Gaussian function of distance between RF centres

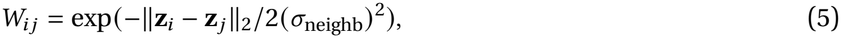

with standard deviation *σ*_neighb_ = *k* × *r_i_*, which defines the size of the normalization neigbourhood in units of RF radii (Simoncelli and Heeger 1998; see parameter Table S1). The model assumes *σ*_neighb_ = *r_i_*, informed by the literature of spatial interactions between stimuli in MT responses (Britten and Heuer, 1999), but other values where tested (Suppl. Fig. S5). At the same time nearby populations encoding the opposite motion direction will show reduced activations to drifting Gabors (in motion opposite to their prefered direction) than to flickering (as seen in PSTH in Supp Fig. S3), effectively generating further divisive input to the population under study for flickering Gabors. We modeled this response to flicker as a fraction *f*_flicker_ of the equivalent drive the same Gabors would generate in the tuned population if they were drifting *D*_flicker_ = *f_d_* Σ*_j_* _∈flicker_ *W_i j_A_j_*, therefore assuming recurrent connections to the oppositely tuned population are also distance-dependent. The response of neuron *i* on a trial was then defined as:

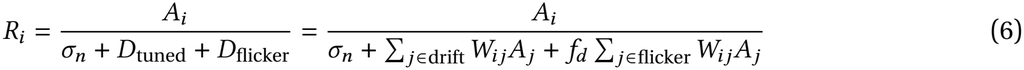

The semi-saturation constant *σ_n_* was calibrated separately for each population and pool width as a factor of the median single-Gabor population drive, with the factor chosen so that all conditions matched the behavioral sublinear summation exponent.

In the network without normalization, we simply defined *R_i_* = *D_i_*. In all networks, the population response to a given stimulus was taken as the sum of all unit responses *R*^pop^ = Σ*_i_ R_i_*.

See Suppl. Table S1 for a full list of model parameters.

### Regression of population responses

We fit the population response *R*^pop^ with the same family of regression models used for choices (eq. 1), stripped of the temporal integration component, of the form:

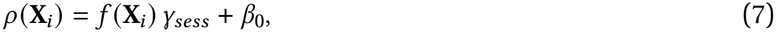

with Gaussian observations *ρ* = *N*(*R_i_^pop^*, σ^2^). All models included a “session” gain *γ_sess_* (controlling for global stimulus eccentricity and size), and an offset *c*. 20% trials were heldout for model comparison. The summation exponent *α* was estimated with *f* (**X***_i_*) = *λ***P***^α^*, where *P* is the motion pulse strength, i.e. the number of moving Gabors in the stimulus, and *λ* is a free weight parameter. Spatial kernels were estimated with *f* (**X**) = (**f**_ret_ ⊙ **f***_rel_*)**X** where *f*_ret_ is a continuous function defined over Gabors’ position relative to the fixation point **z***_s_* and *f_rel_* is defined over Gabors’ normalized position relative to center of the Gabor display **z̃***_s_* = **z***_s_* − **z***_c_* and both functions where parametrized with squared exponential covariance GP priors and constrained to have mean 1 over all Gabors as in the behavioral models. We also fit the reduced, one-dimensional version to poulation responses *R*^pop^, where *f*_ret_ and *f_rel_* are functions of the scalar Euclidean retinotopic (eccentricity *d*_ret_ = ||**z***_s_*||_2_), and relative (*d*_ret_ = ||**z***_s_* −**z***_c_*||_2_) distances. Similarly to the behavioral models, hyperparameters were fit with the EM algorithm, except the summation exponent, which was selected by cross-validation.

## Acknowledgements

We thank J. Pillow for guidance and discussions in the early stages of the study. This work was funded by MICIU/AEI/10.13039/501100011033, through grants PID2020-112838RB-I00 and PID2023-147627OB-I00 to K.W., as well as PID2022-143311NB-I00 and PID2025-175935NB-I00 to A. Hyafil, and through the Severo Ochoa and María de Maeztu Program for Centers and Units of Excellence in R&D (CEX2020-001084-M). Further funding was provided by the US National Institutes of Health / National Eye Institute (NIH/NEI) through grant R01-EY-017366 to A. Huk. We thank CERCA Programme/Generalitat de Catalunya for institutional support.

## Supplementary Material

### Effects of stimulus location on performance

We fit a logistic psychometric function to each session and modeled its slope as a function of the eccentricity of the stimulus center with a linear mixed-effects model (LME), including monkey as a random effect. Psychometric slope did not depend on stimulus eccentricity (slope *β* = −0.02 per degree, 95% CI [−0.43, 0.39], p = 0.94; 203sessions, 3 monkeys; Fig. S1), Allowing the eccentricity effect to differ between monkeys did not improve the fit (likelihood-ratio test, p = 0.45), and including the effect of session date as a covariate did not change the nullx effect of eccentricity on slope (*β* = −0.22 per degree, 95% CI [−0.60, 0.16], p = 0.25).

### MT model parameters

**Table S1.** Model parameters. **Experiment**: inherited from the experimental task. **Literature**: derived from the existing literature. **Explored**: several values simulated and reported here. **Calibrated**: set by a procedure to reach a target property. **Choice**: computational or design choice, not expected to affect the results.

| Parameter | Description | Value | Type | Reference / note |
|---|---|---|---|---|
| **Stimulus** |  |  |  |  |
| Simulated stimulus locations *N*<sub>stim</sub> | Square grid of stimulus centers evenly spaced 2° (all Gabors within 1.7–17°) | 112 | Choice | To match the eccentricities of the behavioral stimuli |
| Trials per stimulus | In each trial, the network input is a random subset of the stimulus Gabors (the drifting Gabors) | 625 | Choice |  |
| Stimulus width | Distance between the outermost Gabor centers (function of stimulus center **z**<sub>*c*</sub>) | 0.37° + 0.8 ‖**z**<sub>*c*</sub>‖<sub>2</sub> | Experiment |  |
| Number of Gabors *N*<sub>*s*</sub> | Number of Gabors per stimulus | 19 | Experiment |  |
| Gabor radius *r*<sub>*s*</sub> | Half the aperture of each Gabor patch (equal to the spacing between Gabors) | 0.1 ‖**z**<sub>*c*</sub>‖ | Experiment |  |
| **Model populations** |  |  |  |  |
| Population size *N*<sub>*p*</sub> | Number of neurons in the network | 3 × 10<sup>4</sup> | Choice |  |
| Cortical magnification (CM) map | Logarithmic map from cortical position *w*<sub>*i*</sub> to RF-center eccentricity, *ε*<sub>*i*</sub> = *e*<sup>*w*<sub>*i*</sub>/(*kα*<sub>1</sub>)</sup> − *a* | – | Literature | (Polimeni et al., 2006) (MT parameters –not DL); only the expansive part affects our stimulus eccentricities) |
| *a* | Extent of foveal magnification | 10° | Literature | (Polimeni et al., 2006) |
| *α*<sub>1</sub> | Foveal log-expansion | 1° | Literature | (Polimeni et al., 2006) |
| *k* | Global scale | 3 | Choice |  |
| RF radius *r*<sub>*i*</sub> | Drawn from a normal distribution, *r*<sub>*i*</sub> ∼ 𝒩(*μ*<sub>*r*</sub>(*ε*<sub>*i*</sub>), *σ*<sub>*r*</sub><sup>2</sup>(*ε*<sub>*i*</sub>)), whose mean increases linearly with eccentricity | *μ*<sub>*r*</sub>(*ε*) = 2° + 0.35 *ε* | Literature | (Raiguel et al., 1995) |
| **Receptive-field profile** |  |  |  |  |
| Heterogeneity length scale *τ*<sub>*h*</sub> | Length scale of the Gaussian-process gain map across Gabor positions | 3° | Calibrated | Single-neuron GUM fits (this study) |
| Heterogeneity scale *κ*<sub>*h*</sub> | Strength of heterogeneous weight added to each Gabor’s input drive | 0.2 | Choice |  |
| **Divisive normalization** |  |  |  |  |
| Interaction extent *k* | SD of the divisive Gaussian weights, in units of the neuron’s RF radius | 1 | Literature | (Britten and Heuer, 1999) |
| Semi-saturation constant *σ*<sub>*n*</sub> | Set as a multiple of the median population-mean drive of one Gabor | 24–230 (one value per *k* value and RF distribution) | Calibrated | To reach a summation exponent of at least 0.7 |
| Strength of flicker inhibition *f*<sub>*d*</sub> | Contribution of flickering Gabors to the divisive pool, as a fraction of the contribution of a drifting Gabor | 0.5 | Explored | Values: 0, 0.3, 0.5, 0.7 |
| **Observation noise** |  |  |  |  |
| Noise SD | SD of the Gaussian noise added to the population response, relative to the SD of that response over stimuli and trials | 0.4 | Choice |  |

**Figure S1.**
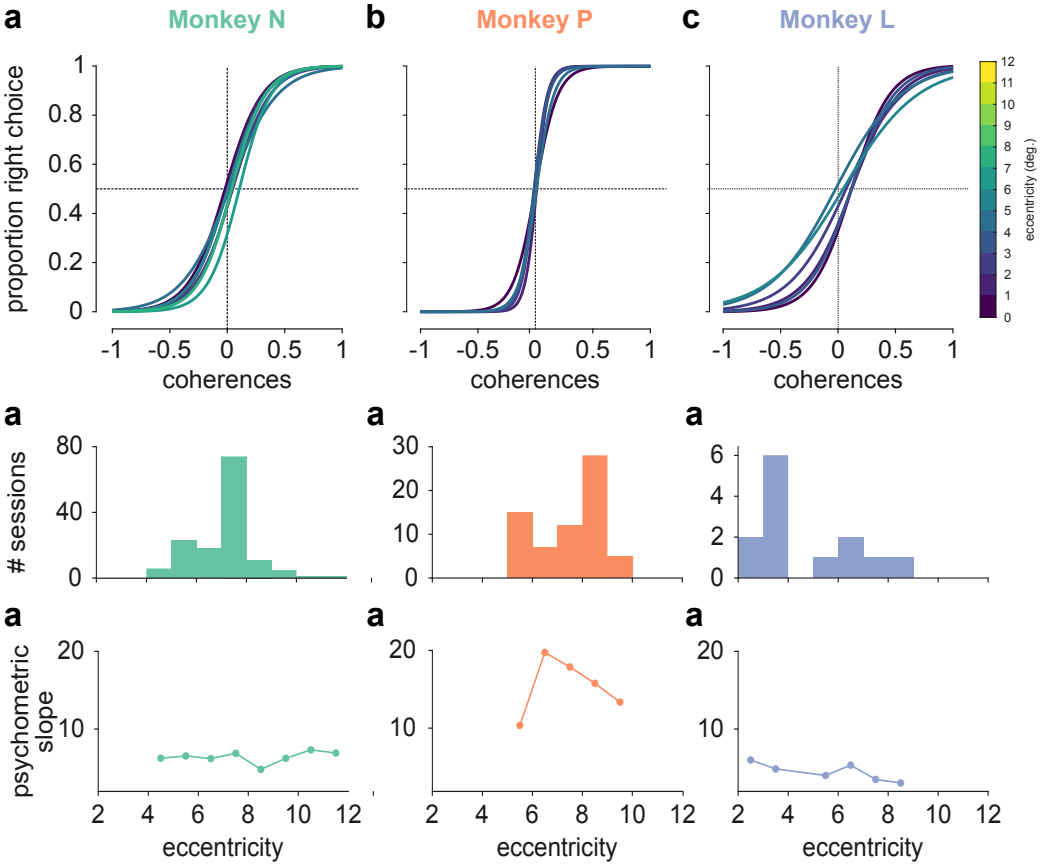
Monkeys’ performance is not affected by stimulus eccentricity. **(a-c)** Psychophysical performance across stimulus eccentricities for each monkey. Each line corresponds to the psychometric curve fit with a logisitic generalized model (GLM) to monkey’s choices for the group of sessions with stimulus centers within the corresponding eccentricity bin. **(a)** Eccentricity-binned psychometric curves for monkey N (88508 trials), **(b)** P (35546 trials),**(c)** and L (15410 trials). **(d-f)** Histogram of the distribution stimulus eccentricities across sessions for monkeys N (d), P (e) and L (f). Same binning as in (a-c) **(g-i)** Slope fit for each psychometric function in (a-c) against the eccentricity bin of those sessions.

**Figure S2.**
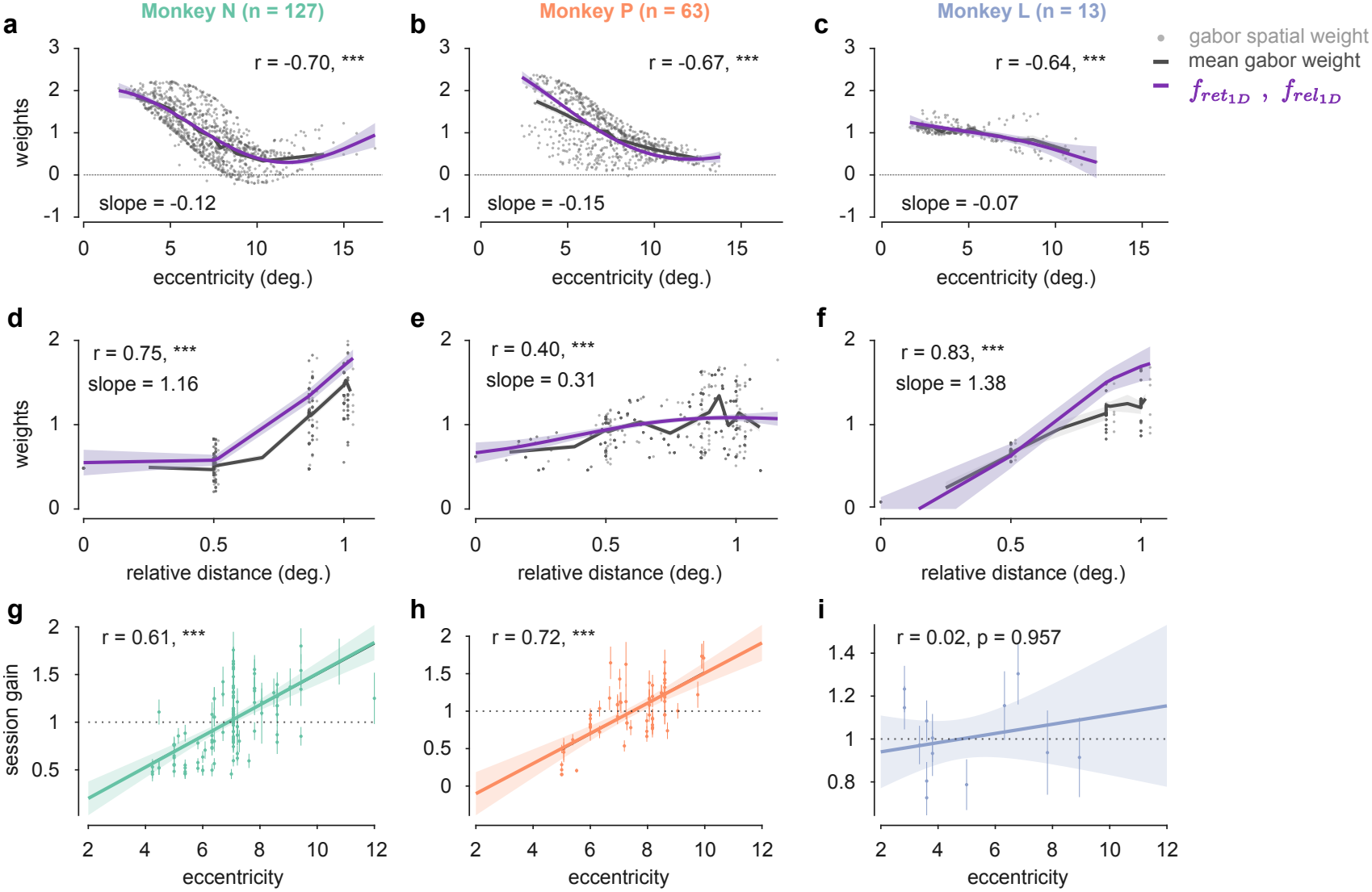
Distance-based spatiotemporal model recapitulates the retinotopic and relative effects on choices. Comparison between the distance based, one-dimensional (purple line) model and the spatiotemporal, two-dimensional model (dots) fits. **(a-c)** The one-dimensional retinotopic kernels *f_ret_* (*d_s_*) predict a weight for each Gabors’ location as a function of their distance to the fixation point (eccentricity). Purple line: retinotopic kernel fit (as in Fig. 3f), shaded area: standard deviation of the posterior fit. Dots correspond to the retinotopic weights fit with the two-dimensional model (as in Fig. 3e). Grey line: moving bin-averaged effect of distance to fovea to Gabor weight from the two-dimensional model. **(d-f)** The one-dimensional relative kernels *f_rel_* (*d_c_*) predict a weight for each Gabors’ location as a function of their distance to the fixation point (eccentricity). Purple line: relative kernel fit (as in Fig. 3i), shaded area: standard deviation of the posterior fit. Dots are the relative weights fit with the two-dimensional model (as in Fig. 3h). Grey line: average effect of distance to stimulus center to Gabor weight from the two-dimensional model. **(g-i)** Session gains agains stimulus eccentricity across sessions, per monkey. For every session (colored dots) the eccentricity of the stimulus center is plotted agains taht session gain from the spatiotemporal (retinotopic + relative) regression. Error bars: posterior std. Gains are set to have mean 1 within each monkey by construction (dotted line). Colored line and shaded area are the fits of gain d̃ate + eccentricity (linear regression per monkey) controlling for session date, plus its 95% confidence interval, so that the slope shows the effect of eccentricity. Pearson’s correlation (*r*) is shown in the text.

**Figure S3.**
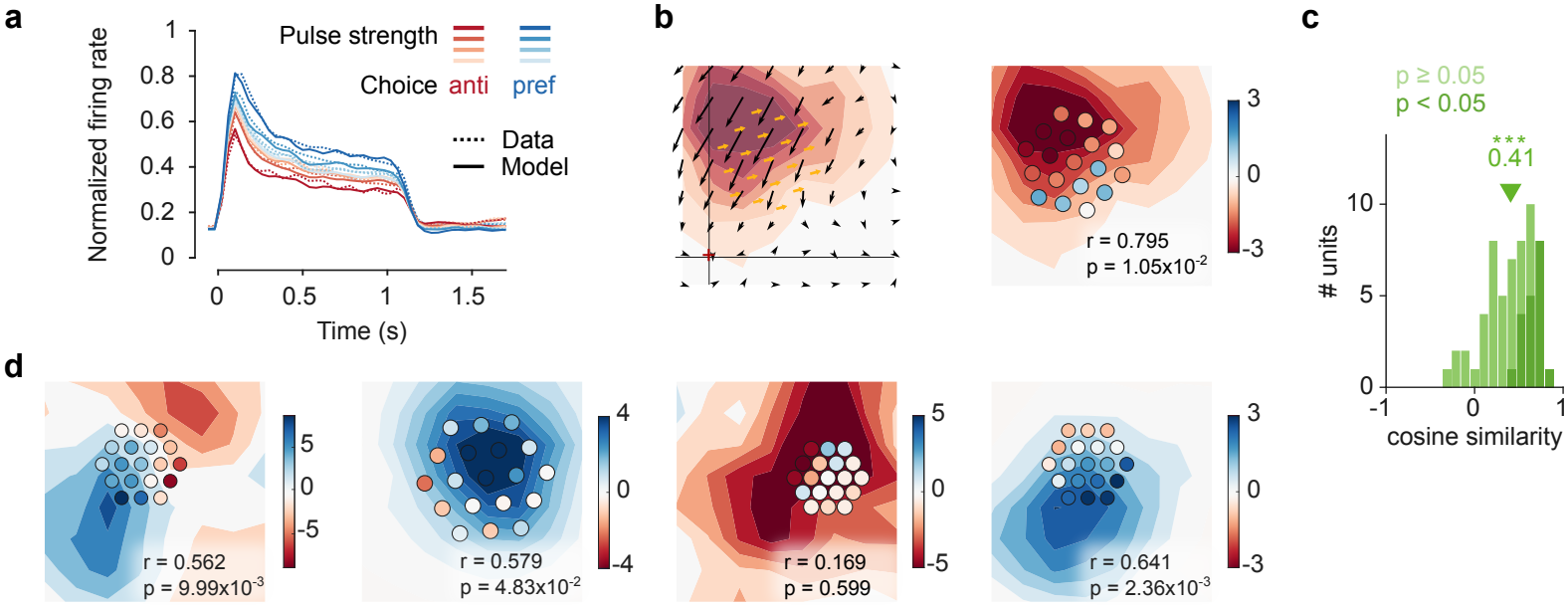
Predicted spatiotemporal kernels recovered MT units responses measured with two different protocols. **(a)** Peristimulus time histogram (PSTH) averaged across the population of MT units (n = 210), sorted by choice and motion strength. Trials were sorted into 8 quantiles by cumulative motion strength (shaded lines), and the animal’s choice in that trial, relative to each neuron’s preferred target (blue: evidence for the preferred target, red: evidence for the anti-preferred choice). Dotted lines: PSTHs from the recorded spikes. Solid lines: PSTHs from spikes sampled with the spatiotemporal model predictions. Average variance explained: 74.6 % ± 2.00 (mean ± STD across all units) **(b-d)** Spatial kernel comparison to receptive fields measured with a flowfield stimulus. **(b)** Flowfield spatial tuning map for an example unit. Left pannel: the arrows show the preferred direction estimated with the flowfield stimulus for a grid of spatial locations. The overlaid heatmap depicts the projection of that map onto the motion axis of the stimulus used during the decision making task and smoothed, with red indicating preference for motion towards the left target and blue denoting preference for motion towards the right target. Yellow arrows show the location of the Gabor-stimulus’ patches, oriented on the motion axis and pointing towards the right target. The left panel shows the same projected map, overlaid with the Gabor-wise spatial kernel predicted with the spatiotemporal GUM for the decision making task plotted with the same color scheme. To quantify the stimilarity between these two maps, we report the zero-intercept correlation (equivalent to cosine similarity). **(c)** Population distribution of the similarity between the two types of receptive field maps for n = 57 units with the flowfield map. Colors indicate the significance of the individual correlation (p < 0.05, dark green). The green arrowhead indicated the population mean (r = 0.41). *** p < 0.001 (one-sample t-test against 0 across the population). **(d)** 4 other example units each showing the left/right preference map from the flowfield stimulus, overlaid with the Gabor-wise spatial weights from the regression model, and the correlation of the two maps.

**Figure S4.**
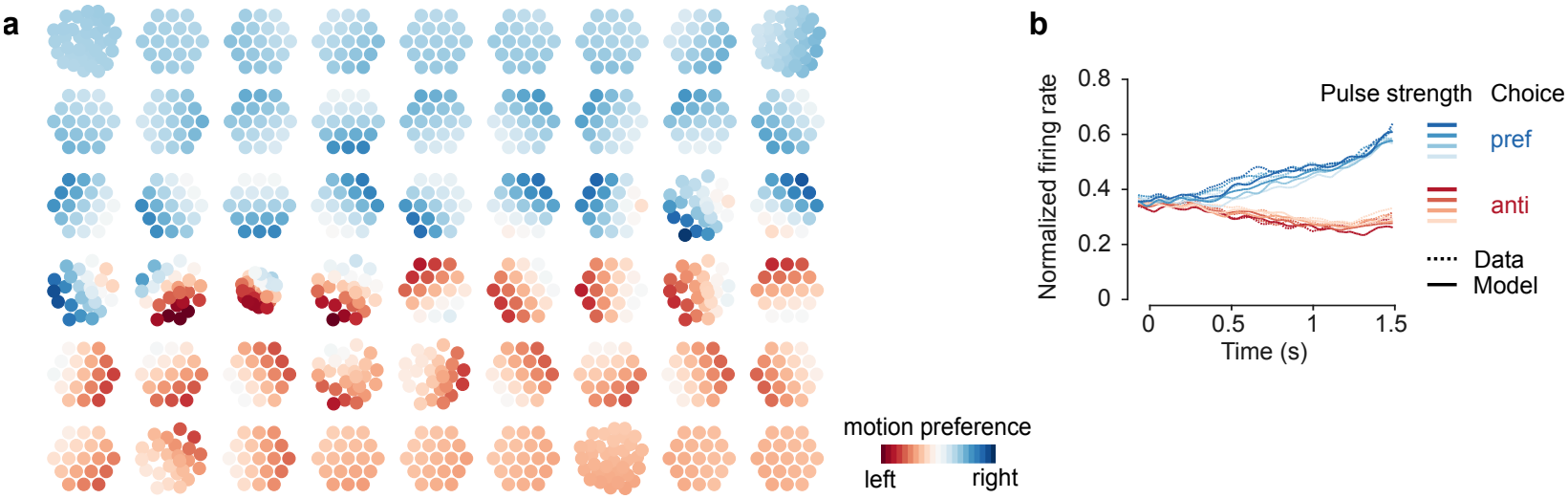
The spatiotemporal GUM predicts flat spatial integration kernels for LIP units. **(a)** Visualization of the spatial gain predicted by the spatiotemporal model for 54 representative LIP units. Colors as in figure 4b. Spatial kernels were constrained to have a mean value of 1. **(b)** PSTH for the population of LIP units (dotted line, n = 173) overlaid with the spatiotemporal model predictions (solid lines), computed as in suppl. Figure S3a. Variance explained: 31.5 % ± 3.28 (mean ± STD across all units).

**Figure S5.**
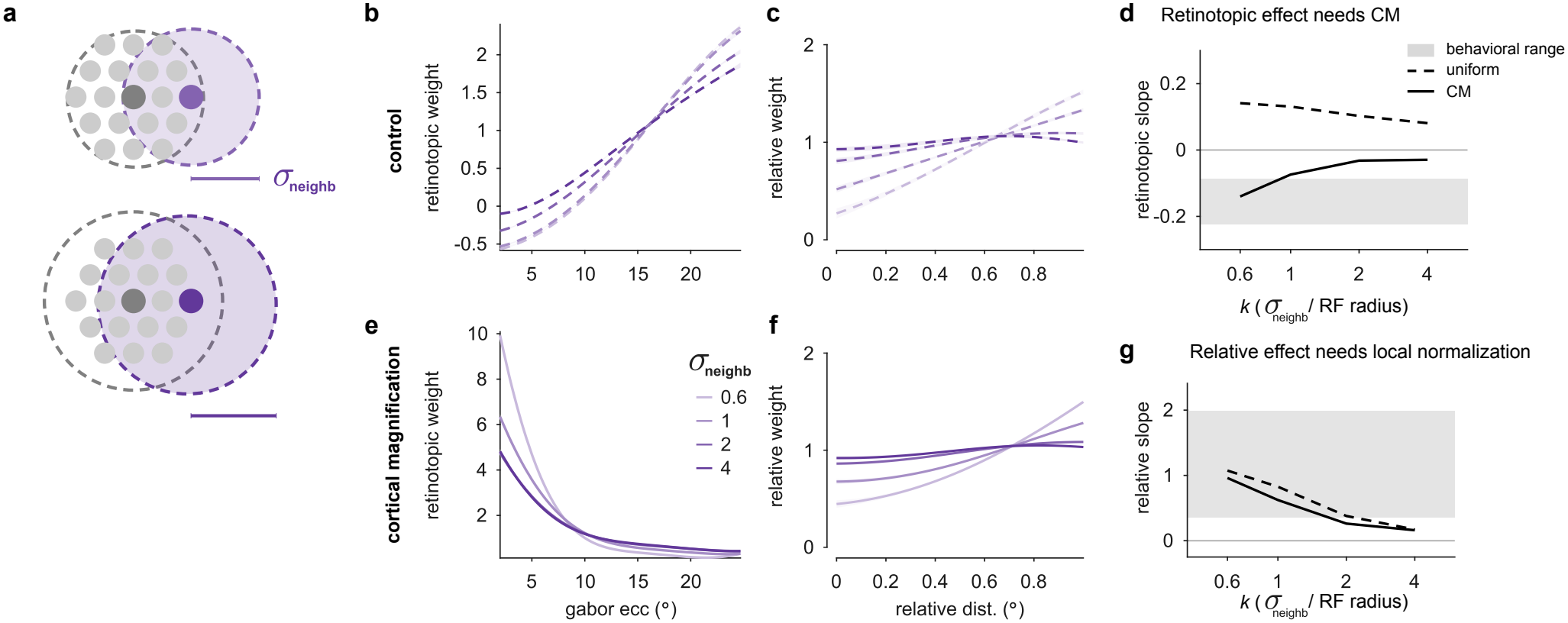
Effect of the size of the normalization neighborhood on retinotopic and relative population kernels. **(a)**Schematic of the 19-Gabor stimulus showing the spatial extent of divisive interactions (the standard deviation *σ*_neighb_ of the Gaussian normalization pool, dashed circles) for a neuron whose RF is aligned with the central Gabor (gray) and for one aligned with a peripheral Gabor (purple). An effective interaction radius comparable to stimulus aperture (top, *σ*_neighb_ ∼ RF radius, since stimulus where scaled to match RF size at each eccentricity) the pool around the central Gabor contains many active neighbors, whereas the pool around the peripheral Gabor contains only about half of the Gabors. When the effective interaction radius is much larger than the stimulus (bottom, *σ*_neighb_ ≫ RF) all Gabors fall within the same pool, which removes the suppression gradient between center and periphery. **(b, c)** One-dimensional kernels fit to response of the control network with uniform RF density, for different values of *σ*_neighb_ (in units of RF radii, darker colors indicate larger normalization area). **(b)** Impact of drifting Gabors on the population response as a function of their distance to the fovea. **(c)** Impact of drifting Gabors on the population response as a function of their relative distance to the stimulus center. **(d)** Slope of the one-dimensional retinotopic kernel as a function of *k* = *σ*_neighb_/RF radius, for the network with uniform RF density (dashed) and the network with cortical magnification (CM, solid). The gray area shows the range of retinotopic slopes of the monkeys’ behavioral kernels. **(e, f)** As (b,c) for the main network with cortical magnification. **(g)** As (d), for the slope of the one-dimensional relative kernel. The gray area shows the range of relative slopes of the monkeys’ behavioral kernels.

